# De Novo Ice-Binding Protein Design with Generative Deep Learning

**DOI:** 10.64898/2026.12.23.776266

**Authors:** Cianna N. Calia, Rosemary J. Eufemio, A. Jasmine Baclig, Jake D. Huynh, Konrad Meister, Francesco Paesani

## Abstract

Designing de novo proteins that recognize inorganic solids represents a significant challenge for current deep learning-based protein design methods. We reasoned that a protein surface that mimics an inorganic crystal could serve as a surrogate target for generating candidate solid binders, enabling the use of binder design models that have proven highly effective for protein targets. Insect antifreeze proteins with large ice-binding surfaces, such as RiAFP from *Rhagium inquisitor*, provide an ideal testing ground for this approach, as their regular threonine arrays contain oxygen spacings closely resembling those in hexagonal ice. We generated binders on the ice-binding surface of RiAFP using RFdiffusion and ProteinMPNN and evaluated 12 designs for ice shaping with nanoliter cryoscopy. One design, a helix bundle labeled h8, variably produced faceted ice crystal shapes including hexagons and bipyramids. Extending h8’s structure yielded a larger design, h8-extN3, that consistently showed thin bipyramidal ice crystals in citrate. This work establishes the feasibility of generating entirely de novo functional ice-binding proteins from scratch with structure-based deep learning, with implications for further innovation in protein-inorganic interface design more broadly.

## Introduction

Methods for designing novel proteins that interact with inorganic crystalline solids are of interest for the development of hybrid biomolecule-inorganic materials with potential applications spanning electronics, biomedicine, sustainability, catalysis, nanotechnology, and beyond^1–9^. However, while recent advances in deep learning have enabled rapid progress in the design of de novo protein binders for protein targets^2, 10–14^, generating novel binders for inorganic solids remains a challenging task. Structural information about protein-inorganic interfaces is limited, and extended inorganic surfaces are highly distinct from chemical contexts such as organic ligand binding that are more widely represented in the training data for protein design models^1, 5, 6, 15, 16^. Approaches to such problems have therefore often relied on the screening of large libraries^17, 18^, on fixed sets of repeat protein scaffolds^3–5^, on pre-specified lattice-matching motifs^6, 7^, and/or on the incorporation of binding residues from natural proteins^19–25^. For instance, given the lack of generative models capable of producing fully de novo binders conditioned on the structure of an arbitrary solid surface, as can be done for a protein target using tools such as RFdiffusion^10^, computational efforts to design ice-binding proteins (IBPs) have exploited known ice-binding motifs from natural proteins^23–25^, limiting the chemical space that has been explored. Strategies for generating novel IBPs from scratch could have broader implications for the development of proteins that bind to other inorganic solid surfaces with reduced constraints on the design space.

Natural IBPs perform several distinct biological functions, all of which stem from their affinity for one or more crystallographic planes of hexagonal ice^26–30^. Antifreeze proteins (AFPs) in cold-dwelling fish and insects induce interfacial curvature between their adsorbed locations on ice crystals, thus lowering the nonequilibrium freezing temperature below the melting point due to the Kelvin effect. This phenomenon, called thermal hysteresis (TH), prevents fatal freezing in a specific temperature range^26–28, 31^. Meanwhile IBPs in plant tissue confer freeze tolerance by inhibiting ice recrystallization (the process in which large crystals grow at the expense of smaller ones), an ability that AFPs also possess^32–34^. Some microorganisms secrete IBPs for the purpose of adhering to or restructuring ice in their environments^35, 36^. Furthermore, plant pathogens such as *Pseudomonas syringae* express large ice nucleating proteins (INPs) that induce frost injury and nutrient release from their hosts^37–39^.

These various functions of IBPs are actively being studied for applications including cryopreservation of biological tissue^40–42^, anti-icing surfaces^43–45^, frost protection in agriculture^46, 47^, and texture control in foods^48–50^. Novel, designed IBPs are of interest both for developing functional proteins with optimal property combinations for specific uses and for understanding the mechanisms underlying various types of ice growth modulation^23, 51, 52^. However, no study has yet assayed a diverse set of entirely de novo, deep learning-generated proteins for ice affinity.

While natural IBPs have diverse structures and binding features^30^, hyperactive insect AFPs have exceptionally flat beta-sheet ice-binding surfaces containing threonine-X-threonine (TXT) motifs (Fig. **1**a). This type of ice-binding site (IBS) effectively mimics ice due to the repetitive arrangement of threonine hydroxyl oxygen atoms with spacings similar to those of water oxygens in the ice lattice^53–55^. We hypothesized that de novo binders generated on one such ice-mimicking protein surface might also bind to ice (Fig. **1**b).

**Figure 1:**
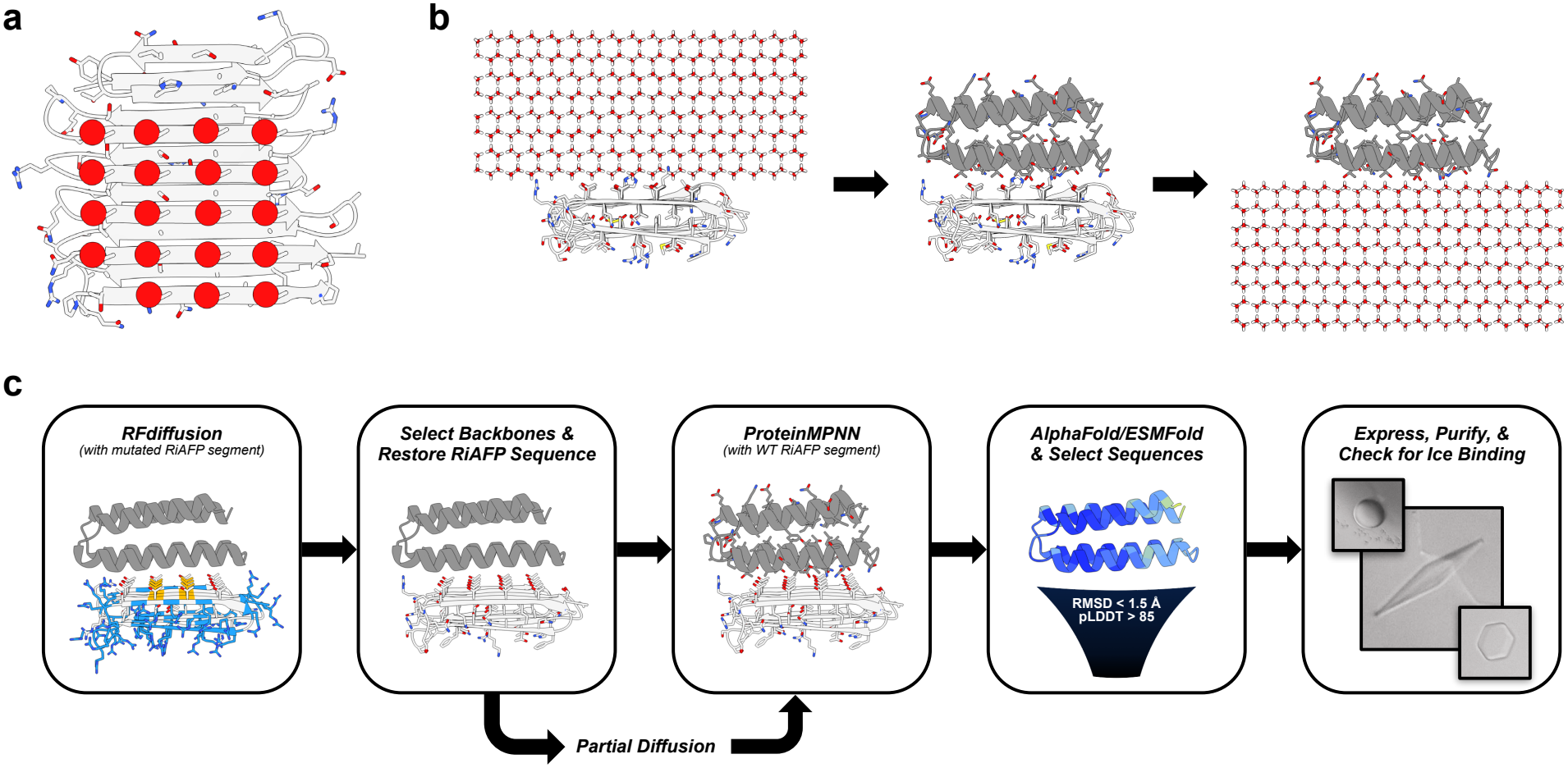
Design of potential IBPs using RiAFP as an ice-mimicking target. (a) The ice-binding site of RiAFP (PDB 4DT5 chain B)^55^, with regularly spaced threonine hydroxyl oxygens shown as red spheres. (b) An overview of our design strategy, illustrating RiAFP, which binds to ice via its lattice-matching threonine array, serving as an ice-mimicking target to generate new binders which we hypothesized might also bind to ice. (c) An outline of our workflow for generating designs on RiAFP’s threonine array and evaluating them for ice binding.

## Results

### Generation of ice binder candidates with a substitute target

Our workflow, outlined in Fig. **1**c, makes use of RFdiffusion^10^ and ProteinMPNN^56^, general-purpose protein-only design models. A typical de novo binder design campaign for a protein target with these tools would involve using RFdiffusion to generate binder backbones conditioned on the target structure, followed by sequence design with ProteinMPNN and screening binder sequences with structure prediction tools^10, 11^. We adapted this approach with the goal of obtaining de novo ice binders by using a natural AFP’s IBS as a stand-in for ice during the generation process.

We used RiAFP, a hyperactive AFP from the longhorn beetle *Rhagium inquisitor*^57^, as the substitute target. RiAFP’s IBS contains a large, flat, very regular threonine array comprised of five parallel beta-strands, each with the pattern TXTXTXT (Fig. **1**a)^55^. We truncated chain B of the crystal structure PDB 4DT5 to remove shorter, less regular strands near the N-terminus. In initial tests, we found that temporary mutations in RiAFP (similar to BindCraft2’s “forced targeting” option^13, 58^) that altered its surface chemistry with minimal change in the IBS shape dramatically improved binder placement (Supplementary Fig. S1 and accompanying description), so with the mutated target we proceeded to generate 3600 backbones with various combinations of RFdiffusion settings (Supplementary Table S1). We selected a diverse subset of compact backbones in contact with the IBS to carry forward to the sequence design step; details of this selection are included in the Supplementary Information.

For the selected backbones, RiAFP’s wild-type (WT) sequence was rethreaded onto its truncated structure to fully restore its native surface chemistry, after which we ran ProteinMPNN to produce binder sequences for each backbone. We reasoned that among our designs, those predicted to interact with RiAFP may not be the most likely to bind to ice; indeed, Supplementary Fig. S6 shows that AlphaFold 2^59, 60^ predictions with the “initial guess” setting only gave low iPAE (interface predicted aligned error) values^11^ for designs predicted in locations distant from where they were designed, especially at RiAFP’s strand edges which are not part of its IBS. We therefore focused on screening the designed binders’ predicted structures as monomers using AlphaFold 2 and ESMFold^61^. Designs with average pLDDT (predicted local distance difference test) values greater than 85 and alpha carbon RMSD (root mean square deviation) values below 1.5 Å with respect to their RFdiffusion backbone for all predicted structures were considered passing. While rethreading RiAFP’s sequence after running RFdiffusion allowed ProteinMPNN to account for its full ice-mimicking threonine surface, we also wanted to include cases where RFdiffusion could explicitly account for the unmodified target. We therefore carried out partial diffusion, in which the initial binder backbone was partially noised and denoised in the presence of the rethreaded target, on a selection of all-alpha and alpha-beta topology designs (Supplementary Fig. S4) and generated and filtered sequences for additional backbones produced in this way.

In total, over 7500 sequences were generated across our regular and partial diffusion batches, of which 964 sequences from 172 backbones passed the structure prediction filtering. Analysis of the designs’ amino acid composition revealed that the interfacial surfaces in contact with RiAFP are rich in threonine, alanine, serine, and asparagine (Supplementary Fig. S8), all of which are found in natural proteins’ ice-binding surfaces^62–66^. Charged amino acids are also depleted among the contacting residues, which is further consistent with the limited presence of charged side chains in natural IBPs’ binding regions^30^. Our workflow thus yielded a diverse set of de novo designed proteins with relatively flat surface regions containing predominantly IBS-compatible residues.

### Experimental characterization of selected designs

We selected 20 passing designs for expressibility evaluation, falling into four structural categories (Supplementary Fig. S9a and Supplementary Table S2). Further details about this selection are provided in the Supplementary Information. Eight selected sequences were alpha-helix bundles (henceforth labeled h1 to h8), on account of the high designability of helical structures (Supplementary Fig. S7); these varied in size, topology, interface residues, and design settings. Four designs with antiparallel beta-sheet interfacial surfaces were also selected (a1 to a4), as well as one design (e1) with an interface containing a strand edge perpendicular to RiAFP’s surface. The remaining seven sequences (p1 to p7) had parallel beta-sheet interfaces with alpha-helices on the opposing side. We were intrigued by this design type, as threonine-rich parallel beta-sheets are also present in the ice-binding surfaces of natural beta-solenoid IBPs^53–55, 66^, and we suspected that the alpha-helical content in our designs’ non-interface regions might lead to better expression outcomes compared to beta-strand majority proteins^68, 69^.

We carried out a small-scale expressibility evaluation in *E. coli* (via GenScript) for the 20 selected designs (Supplementary Fig. S9b and Supplementary Table S2). Based on the results of this evaluation, we chose 12 designs for full expression and characterization, with all four structural categories represented. Fig. **2** displays two views of the predicted structure (in its designed location relative to RiAFP) alongside the experimental outcomes for each design in this set.

**Figure 2:**
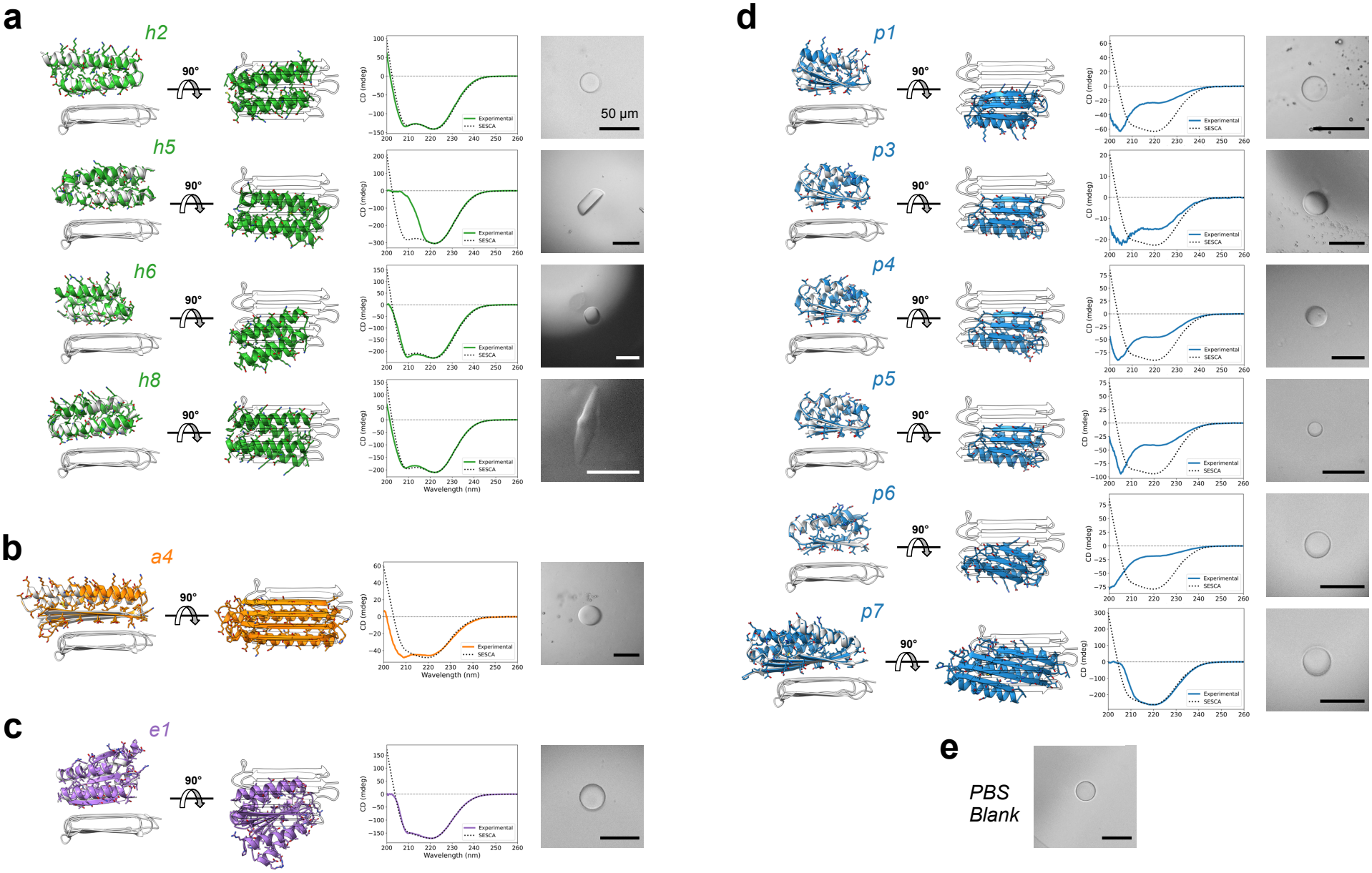
Predicted structures and experimental outcomes for selected designs. (a-d) Summary of the 12 designs evaluated for ice binding, including (a) four helix bundles, (b) a design with an antiparallel beta-sheet interfacial surface, (c) a design with a strand edge in its interfacial surface, and (d) six designs with parallel beta-sheet interfaces. Each row contains, from left to right, two views of the AlphaFold rank 1 structure of the design aligned to its diffused backbone’s location relative to RiAFP, experimental circular dichroism (CD) spectra in PBS buffer at 20 *^◦^*C plotted with normalized predicted spectra (dotted lines) from running SESCA^67^ for the AlphaFold rank 1 structure, and a photograph of an ice crystal growing in the presence of the designed protein in PBS buffer. See Fig. 3, S14, S16, and S17 for additional cryoscopy outcomes for h5, h6, and h8. In the first structure image in each row, the AlphaFold structure is colored green, orange, purple, or blue (by structural category) and is displayed along with the binder backbone and RiAFP in white. The second image in each row displays only the AlphaFold structure with the designed interfacial surface facing out of the page and RiAFP’s position relative to the binder backbone shown with a silhouette. (e) An ice crystal grown with only PBS. All scale bars are approximately 50 µm.

For the purified samples, we measured circular dichroism (CD) spectra in phosphate-buffered saline (PBS) at 20 *^◦^*C. We compared these spectra to normalized theoretical spectra predicted with SESCA^67^ from the AlphaFold rank 1 structure of each design. Of the 12 designs, the experimental and predicted spectra were in agreement for five (h2, h6, h8, e1, and p7), indicating that the secondary structure content of those samples was compatible with their predicted structures (Fig. **2**). The seven remaining designs were in poorer agreement, suggesting varying degrees of misfolding occurred.

We employed nanoliter cryoscopy to investigate the ice-binding capabilities of the 12 designs. In brief, this procedure involves freezing a small sample volume using a nanoliter osmometer, then rewarming it to isolate a single ice crystal and determine its melting point, followed by an annealing period slightly under the melting point to allow the protein to bind, and lastly cooling the sample to directly observe the ice crystal’s growth^70, 71^. Most of the designs yielded circular disc-shaped ice crystals comparable to the PBS blank (Fig. **2**), with no evidence of binding. h5 initially produced an elongated shape, and the disc-shaped crystal for h6 appeared slightly flattened on two opposing sides (Fig. **2**a); upon further examination these proteins yielded at most weakly defined hexagon shapes (Supplementary Fig. S14), suggesting minimal if any ice affinity. Most promisingly, h8 produced a bipyramidal shape in this screening (Fig. **2**a, bottom right), a morphology indicative of ice binding and often seen in the presence of natural IBPs^72–75^. The following sections describe our further characterization of this design and subsequent variants based on it.

### h8: A novel ice-binding protein

h8 is predicted as a small four-helix bundle, with two parallel alpha-helices making up the interfacial surface designed against RiAFP (Fig. **3**a). The first interfacial helix contains two threonines (T3 and T14) with ten other residues in between them, reminiscent of the repeating TXXXAXXXAXX patterns in type I fish AFPs, where X is frequently alanine^64, 76, 77^. However, in contrast to those natural AFPs and designed constructs^23, 24^ that have been based on them, h8’s first helix has a cluster of three asparagines between T3 and T14, and no alanines are present between those threonines. The other interfacial helix (on the right in Fig. **3**a) has serine, alanine, threonine, glutamine, asparagine, and aspartate residues in RiAFP-contacting positions. The non-interfacial surfaces are rich in charged residues. As h8 was the only helical design tested for ice binding that came from a partial diffusion backbone and also the only one with parallel interfacial helices, it is possible that either or both of these distinctions contributed to its binding.

**Figure 3:**
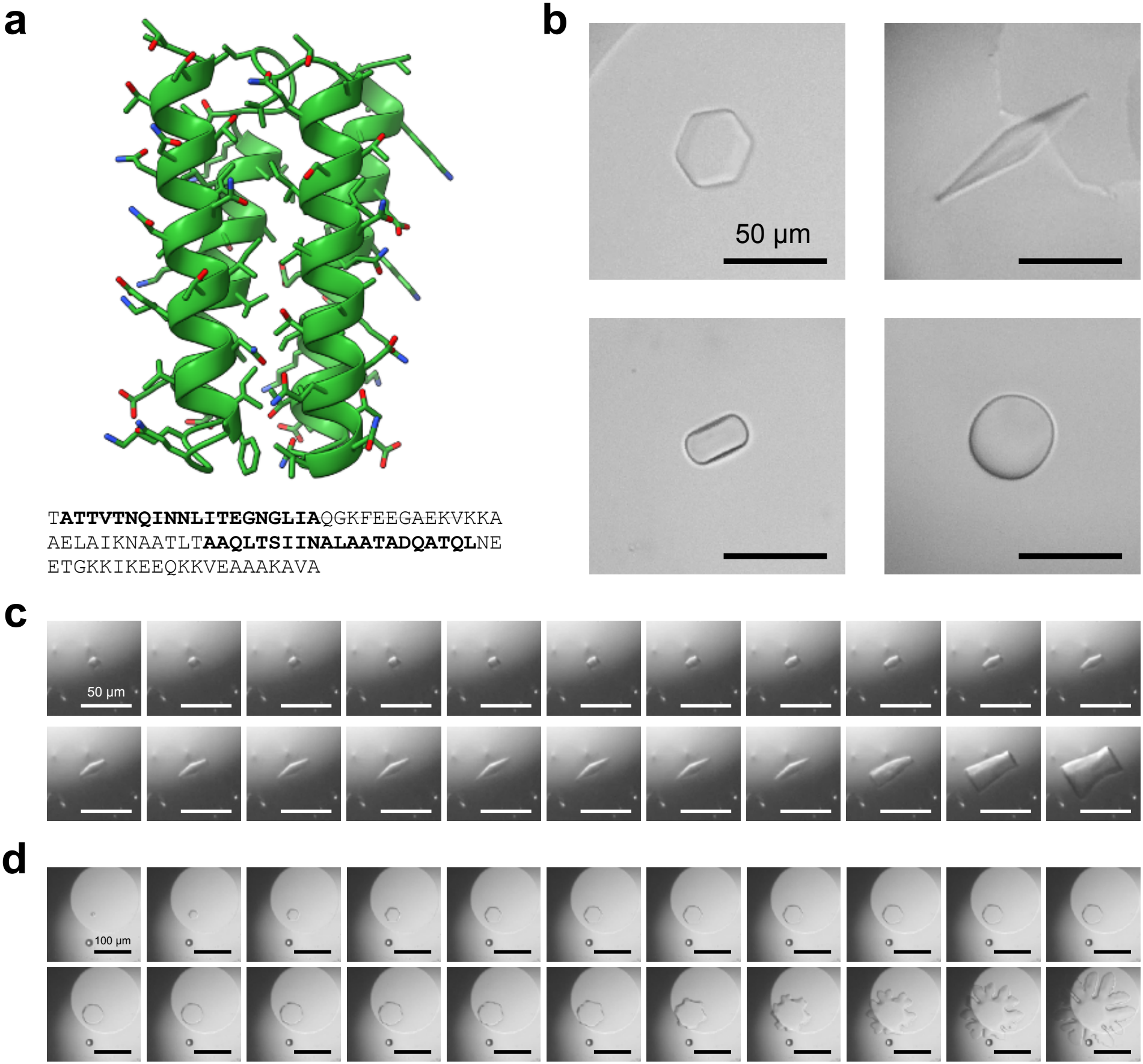
h8’s structure, sequence, and ice shaping outcomes. (a) The AlphaFold rank 1 structure of h8, with the interfacial surface facing out of the page. h8’s sequence is displayed below, with the two interfacial helices in bold. (b) Ice crystal morphologies observed in the presence of h8 (24.9 µM) in PBS, showing a hexagon (top left), a bipyramid (top right), a disc with flattened edges (bottom left), and a circular disc (bottom right). (c) Snapshots of a bipyramidal ice crystal’s formation and growth in the presence of h8 (19 µM) with 0.5 M sodium citrate, at 2-second intervals in order from top left to bottom right. (d) Snapshots of a hexagonal ice crystal’s growth in the presence of h8 (117.1 µM) with 0.5 M sodium citrate, at 2-second intervals. All scale bars are approximately 50 µm except in panel d, where it is approximately 100 µm.

The characteristic ice crystal morphologies that form in the presence of natural IBPs are a result of their adsorption to specific crystallographic planes of ice. In the absence of ice-binding agents, a seed ice crystal will form a circular disc that grows continuously below the melting point (Fig. **2**e). In the presence of AFPs such as those from winter flounder or ocean pout, a disc-shaped seed ice crystal morphs into a blunt hexagonal bipyramid (BHBP) that elongates into a hexagonal bipyramid (HBP) as the temperature is lowered. For isoforms with TH activity, crystal growth is then arrested until reaching the nonequilibrium freezing point at which the adsorbed proteins can no longer restrain the crystal’s expansion and typically a rapid burst of spicular ice growth occurs^72, 75, 78, 79^. For TH-inactive varieties such as pout “SP” isoforms, similar bipyramidal shaping occurs but without full growth arrest^80, 81^. The IBP from perennial ryegrass (*Lolium perenne*)^75, 82, 83^ as well as a bacterial INP segment^84^ have also been reported to show bipyramidal faceting. Meanwhile hyperactive insect AFPs produce crystal morphologies including lemon or rice grain shapes, ovals, and hexagonal plates that are stable over large TH gaps of up to several degrees before bursting, often into flower-like or dendritic shapes^54, 55, 75, 85, 86^. Star or flower-like crystals have been described for solutions containing ice-binding enzymes from overwintering plants^87, 88^ or polysaccharides from birch pollen^89^.

h8 produced faceted crystal shapes indicative of ice binding, but with more variation than is seen for natural IBPs and with atypical concentration dependence. Upon repetition of the cryoscopy experiment in which h8 initially yielded a bipyramidal crystal, a range of different shapes formed (Supplementary Fig. S17). Independent measurements of h8 at a concentration of *∼*24.9 µM in PBS most frequently produced hexagonal crystals (Fig. **3**b, top left and Supplementary Fig. S16,S17) but also yielded bipyramids (Fig. **3**b, top right), discs with two opposing edges flattened (bottom left), and circular discs (bottom right). While it is possible that small hexagons are vertical orientations of bipyramidal crystals, the other shapes are more clearly distinct. A recent study of alpha-helical designs incorporating the binding motif from type I AFPs likewise described a mixture of hexagonal and rectangular crystals for one design^24^. Interestingly, at a higher h8 concentration of 155.7 µM, clear shaping was not seen (Supplementary Fig. S17), in contrast to AFPs which generally maintain consistent shaping (and show greater TH) with increasing concentration.

We also examined h8’s ice shaping in the presence of 0.5 M sodium citrate, which is known to enhance AFPs’ TH activity^90^. The shaping continued to show variation (Supplementary Fig. S17). **Fig. 3c and 3d** display two different examples, the former of a seed crystal forming a BHBP that elongated into a full HBP before an outward burst in which growth resumed predominantly perpendicular to the long axis, the latter of a hexagonal crystal that grew into a dendritic shape as the temperature was lowered. In a subset of the observations in citrate (e.g., Fig. **3**c but not **3**d), the crystal was briefly stable before resuming growth.

To assess the importance of the amino acids designed in contact with RiAFP, we redesigned h8’s interfacial surface in the absence of RiAFP and expressed two of these “no-target” variants (Supplementary Fig. S13 and accompanying design details). Ice crystals growing in the presence of these variants formed a mix of circular discs and weakly defined hexagons in PBS, with no clear enhancement in citrate (Supplementary Fig. S13c). It is possible that the variants maintain some affinity for ice either because h8’s overall shape was more important that its surface chemistry for binding, or because h8 binds to ice in an unexpected orientation. A similar outcome was reported in the aforementioned study of designs based on type I AFP motifs: Knockout variants from that study retained substantial ice recrystallization inhibition activity, suggesting that helix bundles with sufficient geometric complementarity to ice can bind even with drastic mutations in the interfacial surface^24^.

### Generation of extended de novo IBP variants

Our original designs were limited in size based on the area of RiAFP’s ice-mimicking IBS. Past studies have shown that increasing the IBS area can sometimes improve the activity of repetitive natural AFPs^91–93^, and similar reasoning has motivated comparisons of designed solid-binding repeat proteins with different lengths^3, 4, 24^. However, as our approach did not inherently produce repetitive sequences, an extension strategy other than repetition was required. To generate extended variants of h8, we slid RiAFP’s position relative to h8’s through alignment of distinct rows of IBS threonines between its initial and new locations, thus maintaining the regular threonine spacings while providing additional target surface area on which extensions could be diffused. We attempted three different cases based on the direction in which RiAFP was shifted (Fig. **4**a, from left to right): the N case in which h8 was extended from its N-terminus, the C case in which it was extended from the C-terminus, and the L case in which all of h8’s helices were lengthened.

**Figure 4:**
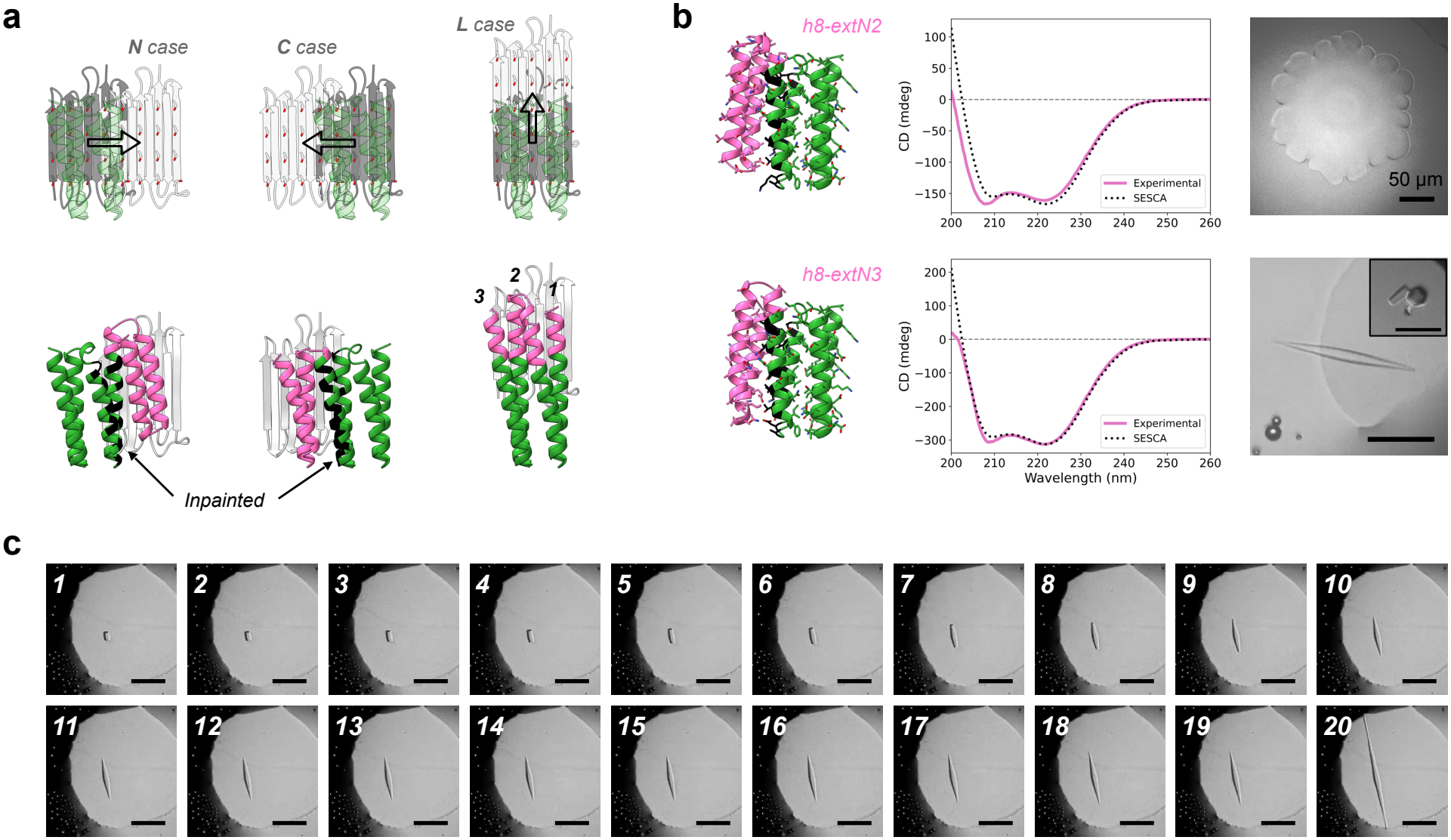
Extension of h8’s structure to produce larger variants. (a, top) The three different directions in which we shifted RiAFP to present exposed target surface area for extending h8. RiAFP’s original location is shown in dark gray, its new location is shown in white, and h8’s backbone position is indicated in transparent green for each case. (a, bottom) Example structures illustrating the three design cases we attempted, showing from left to right: extending h8 from its N-terminus, from its C-terminus, and by elongating its helices. RiAFP’s shifted position is white, h8’s original residues are green, and newly diffused extensions are pink. The N and C cases required masking newly buried residue positions (colored black) with the with “inpaint_seq” flag. The three discontinuous new segments added in the L case are numbered in order from the N- to C-terminus. (b) AlphaFold rank 1 structures, CD spectra (experimental and normalized SESCA predictions), and ice crystal photographs with 0.5 M sodium citrate for the two extended variants that showed ice shaping. The inset in h8-extN3’s ice crystal photograph displays a hexagonal crystal growing alongside a rod-like BHBP. Data for the other five extended designs is included in Supplementary Fig. S18a-c. (c) Snapshots at 2-second intervals of ice crystal growth in the presence of h8-extN3 at 15.7 µM (with citrate). All scale bars are approximately 50 µm.

Following sequence generation with ProteinMPNN (keeping original h8 residues fixed except for positions masked with “inpaint_seq”) and structure predictions with AlphaFold and ESMFold, designs with all six structures having alpha carbon RMSD less than 0.6 Å with respect to the RFdiffusion backbone were ranked by overall average pLDDT, dropping any from the same backbone as a higher-ranking sequence. The top three N sequences, the top two C sequences, and the top two L sequences were expressed. Three rather than two N designs were included because the second- and third-ranked designs in this group had an added interfacial alpha-helix antiparallel to h8’s original interfacial helices, complementing the first-ranked N design and the top two C designs which had new helices parallel to the original ones.

All of the seven expressed designs showed alpha-helical CD signatures compatible with their predicted structures (Fig. **4**b, Supplementary Fig. S18a-c). We screened them for ice binding in the presence of 0.5 M sodium citrate; two showed ice shaping (Fig. **4**b). The second-ranked N-terminally extended design, h8-extN2, caused ice crystals to grow from a disc into a flower-like shape, with irregular indentations along the edges of a roughly hexagonal plate (Fig. **4**b, top right). In the presence of h8-extN3, ice crystals grew as thin rod-like BHBPs that extended into narrow bipyramids (frames 1-10 in Fig. **4**c), at which point the growth slowed for a brief period (frames 11-16); the tips then elongated slightly (frames 17-19) culminating in a rapid burst predominantly along the long axis (frame 20). The thin bipyramidal morphology occurred in all of six independent measurements across three different concentrations (Fig. **4**b,c and Supplementary Fig. S19); in one case, a second crystal with a hexagon shape (possibly a flipped HBP) formed alongside the thin bipyramid (Fig. **4**b, bottom right inset). Interestingly, a version of h8-extN3 with a solubility tag^94^ attached (h8-extN3-GB1) that was evaluated at a higher concentration produced a rod shape that developed indentations at both ends as it grew (Supplementary Fig. S20), suggesting that either N-terminal modification or high concentrations may shift h8-extN3’s preference of crystallographic planes. The shaping effects of both h8-extN2 and h8-extN3 were citrate-dependent, with only circular discs observed when the proteins were in PBS buffer alone (Supplementary Fig. S18d,e). Overall, our extension efforts illustrate a strategy for enlarging a nonrepetitive binder for a regular surface using a small target, while also yielding additional de novo IBPs including h8-extN3 which, in the presence of citrate, approaches the degree of ice growth modification seen for weak AFPs.

## Discussion

Novel materials exploiting interactions between proteins and inorganic solids present an exciting frontier for further protein design efforts^1, 2^. Differentiating between water’s solid and liquid phases has been called the most difficult recognition problem in biology^95^, emphasizing ice’s value as a proving ground for protein-inorganic interface design strategies. Our use of an ice-mimicking protein target to generate de novo IBPs represents a potential way to approach this type of design task using general-purpose protein design tools, building directly on the recent wave of progress in binder design methods for protein targets. Furthermore, our results provide an extensive dataset characterizing ice shaping across a structurally diverse set of fully de novo proteins.

The latest solid-binding protein design efforts have frequently made use of helical repeat proteins^3–6, 24^. Interestingly, our design h8, while nonrepetitive in sequence, is predicted to have two interfacial helices running in roughly the same direction, possibly providing further evidence that parallel alpha-helices are a particularly promising scaffold for binding to inorganic crystals. Meanwhile our extended variants h8-extN2 and h8-extN3 break from this pattern, with their added interfacial helices antiparallel to the original ones.

Our observations of ice growth in the presence of h8 and subsequent variants yielded several outcomes that were surprising in comparison to natural IBP behavior. For instance, the variability in h8’s ice shaping could reflect that the protein exists in multiple distinct multimeric or structural states. Alternatively, if h8 has affinity for multiple crystallographic planes of ice, the plane that is bound first in a specific observation might influence the overall shaping effect by cooperatively facilitating further binding to that same plane, or to other planes which grow more slowly or have greater surface area as a consequence of the initial binding. Furthermore, given h8’s lack of ice shaping at 155.7 µM, we speculate that higher concentrations might favor multimerization that obstructs h8’s IBS.

h8-extN3 induced an ice growth pattern reminiscent of that produced by fish AFPs, but this behavior depended on the presence of citrate. The mechanism by which citrate improves AFP function remains poorly understood, with suggestions that small-molecule TH enhancers may stabilize AFP structures, improve ice adsorption efficiency, or expand the set of ice planes bound, among other possibilities^90, 96–98^. We hypothesize that h8 may have possessed weak affinity for multiple ice planes that was shifted by h8-extN3’s added segment toward a particular plane that is more dramatically affected by citrate’s enhancement. Even with citrate, neither h8 nor h8-extN3 consistently showed significant TH activity. These proteins might be unable to resist engulfment by growing ice after binding, a factor that computational studies have increasingly implicated in the TH activity of natural AFPs^99–102^. It is also possible that their affinity for ice is insufficient for TH, and/or that the crystallographic plane(s) bound did not permit the formation of crystal shapes with growth inhibited across the full surface.

Here we have presented evidence of ice binding in proteins designed entirely de novo with structure-based generative deep learning. Our findings emphasize the value of citrate for sensitive screening of de novo IBP candidates and illustrate that designed IBPs may deviate from straightforward concentration dependence. Beyond informing continued IBP design endeavors, the IBP behaviors we observed also underscore the functional optimizations evolved by natural AFPs: To confer freeze resistance through TH activity, these proteins must not only possess an IBS but also maintain its accessibility at physiologically relevant protein concentrations, and they must interact with a set of crystallographic planes that facilitates growth inhibition over the entire crystal surface to avoid outcomes like the continuously elongating ice rods we saw for h8-extN3-GB1. More broadly, we envision that this work will spark further exploration of surrogate targets and other unconventional design strategies for continued innovation in the generation of protein binders for inorganic solids.

## Methods

### Target structure preparation

We used residues 40 to 138 of chain B from PDB 4DT5^55^ as the target structure. The temporary surface mutations to promote correct binder placement included six threonine-to-valine substitutions and the replacement of most exposed non-IBS residues with arginine, resulting in this sequence: RTRTRTRTGRGRRRRRRRRGRGTAVTVATGRARARSRARGRGTAVTVATGRRGGRARGRARTRRRRRRRTRTRTRTGRGRRRRRRRARRTAVTVVTARR. The WT sequence (STSTATATGRGATARSTSTGRGTATTTATGTASATSNAIGQGTATTTATGSAGGRATGSATTSSSASQPTQTQTITGPGFQTAKSFARNTATTTVTASH)^57^ was rethreaded prior to running ProteinMPNN, and the rethreaded target was used in all partial diffusion runs.

For the extended h8 designs, the RiAFP segment with the WT sequence was used in all RFdiffusion runs. Different sets of RiAFP’s IBS threonines were aligned to shift the target, starting from the RFdiffusion backbone structure file containing h8’s backbone and the PDB 4DT5 segment in RiAFP’s original relative location. For the N case, RiAFP’s new position was determined by aligning threonines 41, 43, 45, 47, 64, 66, and 68 to the initial locations of threonines 129, 131, 133, 135, 111, 113, and 115, respectively; threonine 109 was not used for alignment because of its distinct rotameric state. The unaltered binder backbone and the relocated target were in the resulting input file for generating extended structures. For the C case, threonines 129, 131, 133, 135, 111, 113, and 115 were aligned to the original positions of 41, 43, 45, 47, 64, 66, and 68, and for the L case threonines 41, 43, 62, 64, 82, 84, 111, 129, and 131 were aligned to 45, 47, 66, 68, 86, 88, 115, 133, and 135.

### RFdiffusion

The settings for all RFdiffusion batches are summarized in Supplementary Table S1. We used the original version of RFdiffusion^10^. Across all batches, two central residues in RiAFP’s IBS (positions 84 and 86 following the numbering in the crystal structure) were provided as hotspots. Some generated binder backbones were truncated to reduce overhang or remove potentially problematic terminal regions, like that in Supplementary Fig. S5a, or to increase diversity. The N and C case extended h8 backbones were filtered using DSSP^103^ to exclude any that did not contain six alpha-helices; this removed problematic backbones with long single-helix extensions protruding past RiAFP’s IBS as well as those in which the newly diffused residues were in contact with RiAFP’s strand edges. Additional RFdiffusion details are provided in the Supplementary Information.

### ProteinMPNN

ProteinMPNN settings are also summarized in Supplementary Table S1. We primarily used a sampling temperature of 0.000001 but also tried 0.1 to increase the sequence diversity for a subset of backbones that were designable using the lower temperature. A default of 16 sequences were sampled per backbone for non-partial diffusion batches. We generated additional sequences for a selection of designable backbones that had interesting and/or uncommon features, e.g. parallel beta-sheets contacting RiAFP, an interfacial strand edge perpendicular to RiAFP’s IBS, or parallel alpha-helices in the interface, and for a batch of especially large designs. Eight to 16 sequences per backbone were sampled for the partial diffusion batches. For all cases except the h8 no-target variants and the extended h8 designs, we ran ProteinMPNN via ColabDesign’s^104^ designability_test.py script, and no binder positions were fixed. For the no-target variants, we used a local installation of the v_48_020 ProteinMPNN model, generated 32 sequences at each of two temperatures (0.000001 and 0.1), and kept all positions fixed except for those that had been in contact with RiAFP (based on an 8-Å alpha-carbon distance cutoff): 3, 7, 10, 11, 14, 17, 18, 21, 49, 52, 53, 56, 57, 60, 61, 63, and 64. For the extended designs, we used the v_48_020 ProteinMPNN model combined with custom wrapper scripts to specify fixed positions, which included all h8 residues kept in the structure except for inpainted positions. We generated 16 sequences with a temperature of 0.000001 for every extended h8 backbone used. Cysteines were prohibited for all designs in this work.

### Structure prediction, editing, and analysis

AlphaFold predictions were carried out with the ColabFold implementation of AlphaFold 2^60^, using single-sequence mode, three recycles, no relaxation, no templates, and the five AlphaFold 2 ptm models. The only exception is the data in Supplementary Fig. S6, which came from the AlphaFold 2 initial guess implementation^11^ in the ColabDesign toolkit, run via the designability_test.py script. ESMFold was also run via ColabFold, with version 1 and three recycles. We employed UCSF Chimera/ChimeraX^105, 106^ for structure visualization and also for structure editing, such as the temporary surface mutations in RiAFP and the target shifting for the extended designs. We used Biopython^107^ to calculate the average pLDDT and RMSD across all alpha carbon atoms in the designed binders, to identify RiAFP-contacting residues, and for DSSP analysis. Sequence threading was accomplished by using Python scripts to modify the text in PDB files.

### In silico property predictions

NetSolP^108^ was run using the ESM1b model^109^ (Supplementary Table S2). SESCA predictions were performed for AlphaFold rank 1 structures with default settings, including the DS-dT basis set^67^. Each predicted spectrum was normalized to match the distance from zero to the minimum value in the experimental spectrum, as we focused our analysis on wavelengths above 200 nm due to the PBS buffer^110^ and positive features mainly fell below this cutoff. After normalization, the predicted spectra all had a large positive peak below 200 nm that was predominantly absent from the experimental spectra in PBS (Supplementary Fig. S15a). However, this peak was present in a spectrum measured after dialyzing h8 into water (Supplementary Fig. S15b).

### Protein expression and purification

All sequences expressed are displayed in Supplementary Tables S5 and S6. MGSSHHHHHHSSG was added at the N-terminus of each design to enable expression and nickel-affinity purification. Custom protein expression services were ordered from GenScript. These services encompassed transforming *E. coli* BL21 Star^TM^ (DE3) competent cells with the recombinant pET30a plasmid, inoculating TB medium containing kanamycin with one colony, and incubating at 37 *^◦^*C and 200 rpm. When the OD600 reached approximately 1.2, expression was induced using 0.5 mM IPTG and continued at 15 *^◦^*C for 16 hours. For the small-scale expressibility evaluation, the volume was 4 mL. For the full expression, the volume was 0.5 L or 1 L (see Supplementary Table S3 for details and expression outcomes). SDS-PAGE gels (and also western blot results from the expressibility evaluation) are shown in Supplementary Figs. S10-12. An anti-His antibody (GenScript, Cat. No. A00186) was used for the western blots.

After harvesting the cells via centrifugation, the pellets were resuspended in lysis buffer (50 mM Tris-HCl, 150 mM NaCl, pH 8.0) and sonicated. Each protein was purified with a one-step purification using either a nickel column or GenScript’s Ni-Charged MagBeads and eluted with imidazole, after which it was filtered with a 0.22-µm filter. The concentrations of the purified samples, in a final buffer of PBS at pH 7.4, are listed in Supplementary Table S3.

### Experimental circular dichroism

200 µL of each purified sample in PBS (pH 7.4) was loaded into a cuvette with a pathlength of 1 mm and measured at 20 *^◦^*C using a Jasco J-1500 Spectropolarimeter (JASCO Inc., MD, USA). The concentrations used are listed in Supplementary Table S4. Each scan was performed continuously from 180-270 nm with a scanning speed 100 nm/min, data pitch of 0.1 nm, and accumulation of 3. PBS served as a blank. Our interpretation of the CD spectra focused on wavelengths above 200 nm on account of the PBS buffer^110^. The BestSel webserver^111, 112^ was used for spectral deconvolution and fold recognition, with a wavelength range of 200-250 nm used to determine structure content. For the CD spectrum of h8 in water (Supplementary Fig. S15b), the sample in PBS was dialyzed (Snakeskin Dialysis Tubing, 3.5 MWCO, Thermo Fisher) against water for 18 h prior to CD.

### Nanoliter cryoscopy

The purified samples were evaluated for ice shaping and thermal hysteresis using a Clifton Nanoliter Osmometer as described previously^70, 71^, with a cooling rate of 0.075 *^◦^*C/min and an annealing time of 2 minutes. The magnification was 100x. The crystal shapes reported formed during cooling. The protein concentrations used are included in Supplementary Table S4. For observations in the presence of citrate, a 2 M stock of sodium citrate (dihydrate) (Sigma-Aldrich) in water, adjusted to pH 7.5, was prepared and then added to the protein solutions to achieve a final concentration of 0.5 M citrate. The original screening of the 12 designs in Fig. **2** was carried out without citrate. The extended h8 variants were screened for ice binding with citrate to reduce the likelihood of false negatives because these proteins were initially obtained at lower concentrations. Following this initial screening in citrate, h8-extN2 and h8-extN3 were also checked in just PBS. All ice crystal photographs were converted to grayscale for consistency, and the brightness and/or contrast were sometimes adjusted for greater clarity.

## Data Availability

Data will be made available on Zenodo.

## Code Availability

Custom scripts and notebooks used in this work will be made available on Zenodo.

## Acknowledgments

The AI-based protein design component of this work was supported by the Air Force Office of Scientific Research under award nos. FA9550-20-1-0351 and FA9550261B096 to F.P. The experimental measurements were supported by awards to K.M. from the National Science Foundation (grant no. 2336558) and the Department of Defense (DoD) through the Defense Established Program to Stimulate Competitive Research (award no. FA9550-24-1-0197). C.N.C. was partially supported by a San Diego Fellowship. We are grateful to Jayden Brandt for technical assistance with experiments, and to Arthur L. DeVries, Suman Saha, Aarushi Dandin, and Arthur J. Altunc for insightful discussions and feedback. C.N.C. also thanks the ColabBio Discord community for helpful answers about protein design methods.

## Author Contributions

C.N.C. and F.P. conceived the research. C.N.C., R.J.E., K.M., and F.P. designed the research. C.N.C. and J.D.H. performed the computational design and analysis. R.J.E. and A.J.B. carried out the experiments. C.N.C., R.J.E., A.J.B., and K.M. analyzed the results. C.N.C., R.J.E., and K.M. wrote the original draft of the manuscript. C.N.C., R.J.E., K.M., and F.P. contributed to subsequent revisions. F.P. and K.M. acquired funding. F.P. administered the project.

## Competing Interests

C.N.C. and F.P. are inventors on a patent application covering designs described in this study. The other authors declare no competing interests.

## Additional Information

### Supplementary information

The Supplementary Information contains the following: additional design details such as RFdiffusion and ProteinMPNN settings, backbone selection details, in silico analyses of the generated designs in aggregate, expression selection details, expression outcomes, gel images, concentrations used for the experiments, all sequences expressed, details about the no-target variants, and additional CD and cryoscopy data.

