## Supplementary Information for "De Novo Ice-Binding Protein Design with Generative Deep Learning"

[*] *email: ccalia@ucsd.edu, rosemaryeufemio@boisestate.edu, konradmeister@boisestate.edu, fpaesani@ucsd.edu*

### Contents



**1 Additional Design Details** **S3**

- 1.1 Additional RFdiffusion details . . . . . S3
- 1.2 Backbone selection details . . . . . S6
- 1.3 Analysis of designs in aggregate . . . . . S11

**2 Additional Experimental Details** **S14**

- 2.1 Expression selection details . . . . . S14
- 2.2 Expression details and outcomes . . . . . S19
- 2.3 The h8 “no-target” variants . . . . . S26
- 2.4 Additional CD and cryoscopy data . . . . . S28

### 1 Additional Design Details

**1.1 Additional RFdiffusion details** In initial tests with the truncated RiAFP target structure (PDB 4DT5[1]), RFdiffusion[2] rarely produced binder backbones located on the threonine array, despite our specification of hotspot residues in the center of the array (Supplementary Fig. **S1**). We suspect that RiAFP’s IBS is challenging to target because of its flatness and relative hydrophilicity, in contrast to hydrophobic sites and grooves that are more readily targetable with binder generation tools[3–5]. To improve binder backbone placement, we artificially modified the truncated RiAFP structure to temporarily alter its surface chemistry. We reasoned that adding hydrophilic arginines in the non-IBS surfaces should discourage contacts outside the IBS, while mutating a central patch of IBS threonines to valines should encourage binder placement on the IBS with minimal change in shape. This temporary mutation strategy is similar to the “forced targeting” option available in BindCraft2[6,7]. Tests confirmed that these mutations improved the proportion of binder backbones located on the IBS (Supplementary Fig. **S1**).

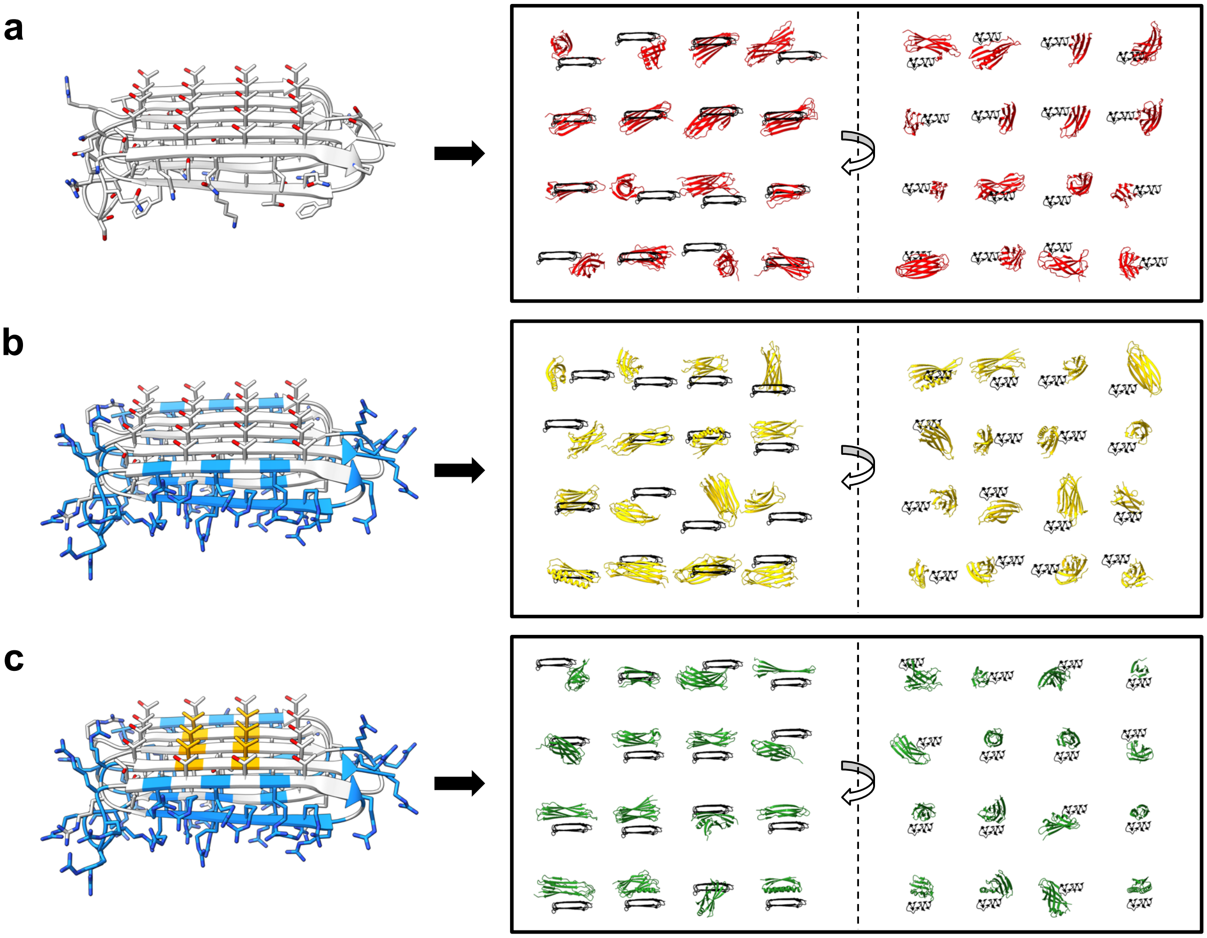


**Figure S1**: **Target modification tests.** Outcomes of RFdiffusion[2] test runs using three versions of RiAFP: (a) PDB 4DT5 chain B[1] residues 40-138 without sequence changes, (b) a version with exposed non-IBS residues changed to arginine (blue), and (c) a version with exposed non-IBS residues changed to arginine and six threonine-to-valine substitutions (orange) in the IBS. For each case, the target structure (with its IBS facing upward) is shown on the left, and two different views of sixteen generated backbones are shown on the right, with RiAFP colored black and the binder backbones red, yellow, and green, respectively.

**Table S1**: RFdiffusion and ProteinMPNN[8] settings for all design batches.

| Batch Label | # Binder Residues | Backbones Generated | Backbones Used[1] | Noise Scale[2] | RFdiffusion Model | Partial Diffusion | Seqs per Backbone[3] | ProteinMPNN Temperature |
|---|---|---|---|---|---|---|---|---|
| 1 | 100-200 | 100 | 10 | 0 | Complex_beta | No | 32 | 0.000001 |
| 2 | 75-150 | 500 | 17 | 0 | Complex_beta | No | 16 | 0.000001 |
| 3 | 90-170 | 500 | 15 | 0 | Complex_beta | No | 16 | 0.000001 |
| 4 | 60-95 | 500 | 49 | 0 | Complex_beta | No | 16 | 0.000001 |
| 5 | 60-110 | 500 | 13 | 0.5 | Complex_beta | No | 16 | 0.000001 |
| 6 | 80-150 | 500 | 107 | 0.25 | Complex_base | No | 16 | 0.000001 |
| 7 | 75-150 | 1000 | 93 | 0 | Complex_beta | No | 16-32 | 0.000001 |
| 8 | 92 | 50 | 26 | 0 | Complex_beta | 25 steps | 8 | 0.000001 |
| 9 | 74 | 50 | 7 | 0 | Complex_beta | 30 steps | 8 | 0.000001 |
| 10 | 125 | 50 | 22 | 0 | Complex_beta | 25 steps | 8 | 0.000001 |
| 11 | 95 | 50 | 22 | 0 | Complex_beta | 28 steps | 16 | 0.000001 |
| 12 | 67 | 50 | 15 | 0 | Complex_beta | 28 steps | 16 | 0.000001 |
| 13 | 91 | 20 | 17 | 0 | Complex_base | 28 steps | 8 | 0.000001 |
| 14 | 91 | 20 | 18 | 0 | Complex_base | 28 steps | 8 | 0.000001 |
| h8-extN | 134-139[4] | 200 | 122 | 0 | InpaintSeq | No | 16 | 0.000001 |
| h8-extC | 134-139[5] | 200 | 138 | 0 | InpaintSeq | No | 16 | 0.000001 |
| h8-extL | 111-129[6] | 200 | 200 | 0 | Complex_base | No | 16 | 0.000001 |

[1] Counting multiple distinctly truncated versions separately, if any.

[2] Value for RFdiffusion's noise_scale_ca and noise_scale_frame.

[3] We sampled 32 additional sequences with a temperature of 0.000001 for a selection of designable backbones from multiple batches that had interesting and/or uncommon features, such as parallel beta-sheets contacting RiAFP, interfacial strand edges perpendicular to RiAFP's IBS, or parallel alpha-helices in the interfacial surface. We also generated 32 sequences with a temperature of 0.1 for several designable backbones to add greater diversity.

[4] Total length including original h8 residues and added residues. Contigs input: 45-50/A3-91/0 B92-190 Inpainted positions: A4-5/A8/A12/A15/A19/A22/A24/A27/A30-31/A34/A38/A41-42

[5] Total length including original h8 residues and added residues. Contigs input: A1-89/45-50/0 B92-190 Inpainted positions: A48/A52/A55/A59/A62-63/A66/A70/A73-74/A77-78/A80-81/A84-85/A87-88

[6] Total length including original h8 residues and added residues. Contigs input: 8-12/A3-41/15-25/A49-89/8-12/0 B92-190

**1.2 Backbone selection details** At the outset, it was unclear what combination of RFdiffusion settings would be optimal for this task. We therefore tried a number of distinct combinations, differing in the binder length range, noise scale, and model checkpoint used, and visually inspected all generated backbones. The model weights had a particularly striking effect, with the Complex_base parameters producing predominantly helical binder backbones and the Complex_beta parameters producing much more diverse structures (Supplementary Fig. **S2**), as expected[2]. Even with the mutated target structure, the majority of generated backbones were of low quality, e.g. having alternative locations, significant overhang, small contact area with RiAFP, unreasonable folds such as a single beta-sheet, long helices protruding far from the target, or all-beta structures, which we considered undesirable as they have been reported to have poor expression outcomes[9].

To obtain high-quality designs while using computational resources efficiently, we preferred to design a large number of sequences per backbone for a relatively small number of high-quality backbones rather than a smaller number of sequences for each of many mostly low-quality backbones. We therefore selected a diverse but not exhaustive sample of the backbones to use for sequence generation, including at least several from every combination of RFdiffusion settings. This selection was made via visual inspection of groups of backbones considering the following factors: location on RiAFP's IBS with substantial contact area; minimal overhang; compact, reasonable structures without long protrusions; and structural diversity. All-beta structures were common among designs generated with the Complex_beta model but we selected only a small number of these, due to concerns about poor expression[9]. The distinction between the distribution of selected backbones and the raw batches can be seen by comparing Supplementary Fig. **S3** to

Supplementary Fig. **S2**.

Seven starting points were used for partial diffusion (Supplementary Fig. **S4**). They included alpha/beta structures of varying lengths with parallel strands contacting RiAFP as well as two four-helix bundles, one with two antiparallel interfacial helices and the other with two parallel interfacial helices (which gave rise to h8’s backbone). Some of these starting points came from truncating initial backbones, as illustrated in Supplementary Fig. **S5**. As the “p” topology was relatively uncommon among our initial generated backbones, partial diffusion helped to expand this set. Four-helix bundles on the other hand were common among the initial backbones.

For the h8 extension L case, all generated backbones were used for sequence design. For the N and C cases, the majority of backbones had two added alpha-helices in addition to h8’s four original helices; all of those were used. Other backbones from these batches were not used as they had either one long new helix extending past RiAFP’s IBS or extensions contacting RiAFP’s strand edges. The removal of those backbones was accomplished by using DSSP[10] to filter out any that did not contain six alpha-helices.

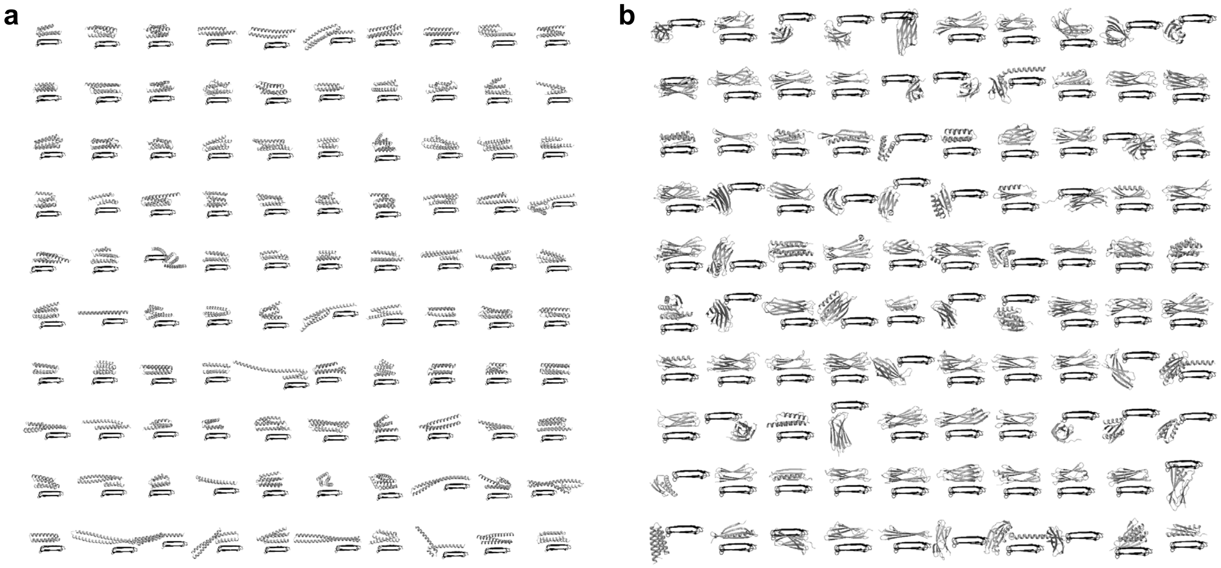



**Figure S2**: **Comparison of Complex_base and Complex_beta RFdiffusion parameters.** The first 100 backbones generated from (a) batch 6 and (b) batch 7, with RiAFP in black and the binder backbone in gray for each.

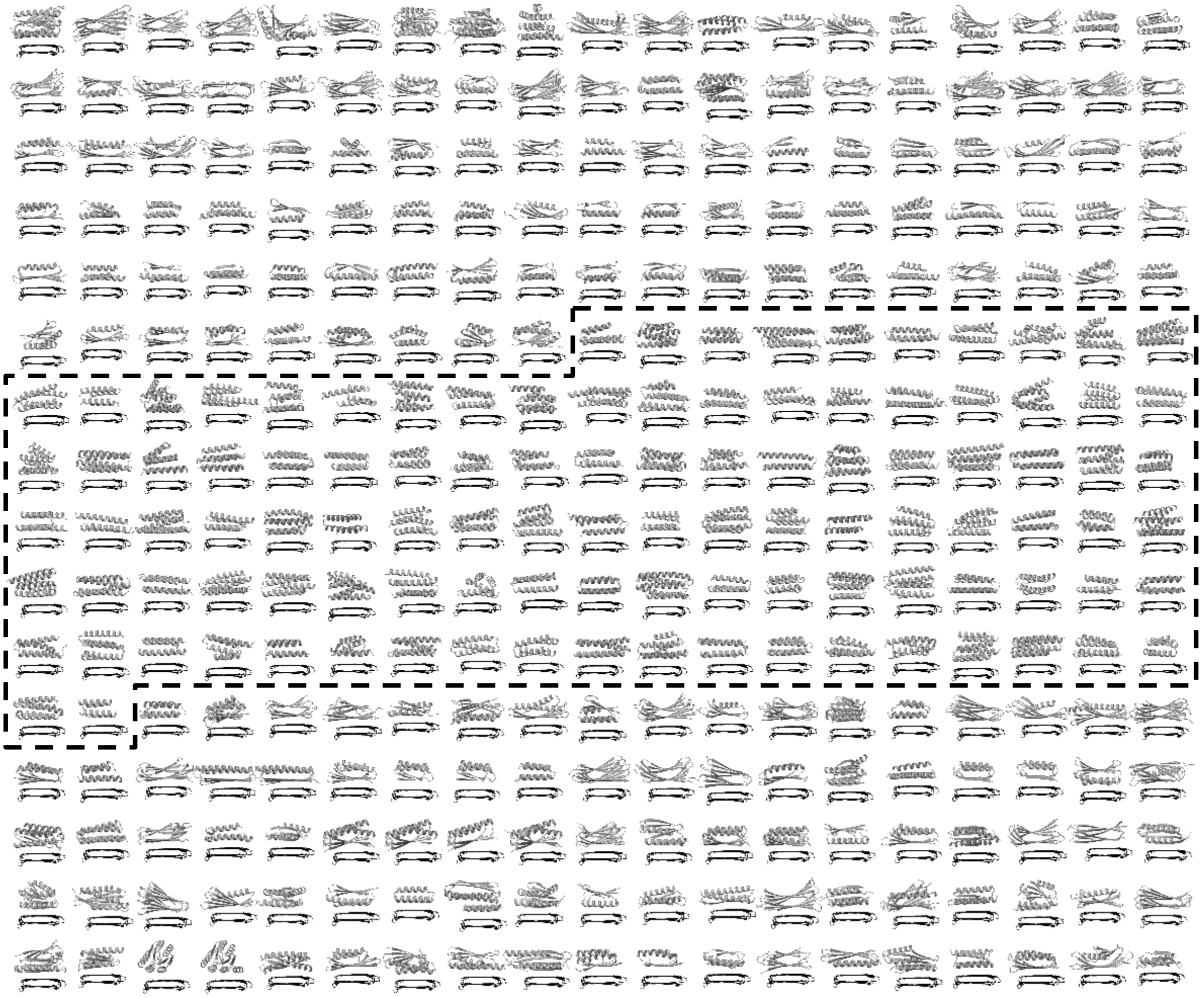

**Figure S3**: **Selected backbones.** All non-partial diffusion backbones used for sequence generation, with RiAFP in black and the binder backbones in gray. This set does not include the extended h8 designs. The dashed box surrounds the designs that were generated with the Complex_base model; the rest came from the Complex_beta model.

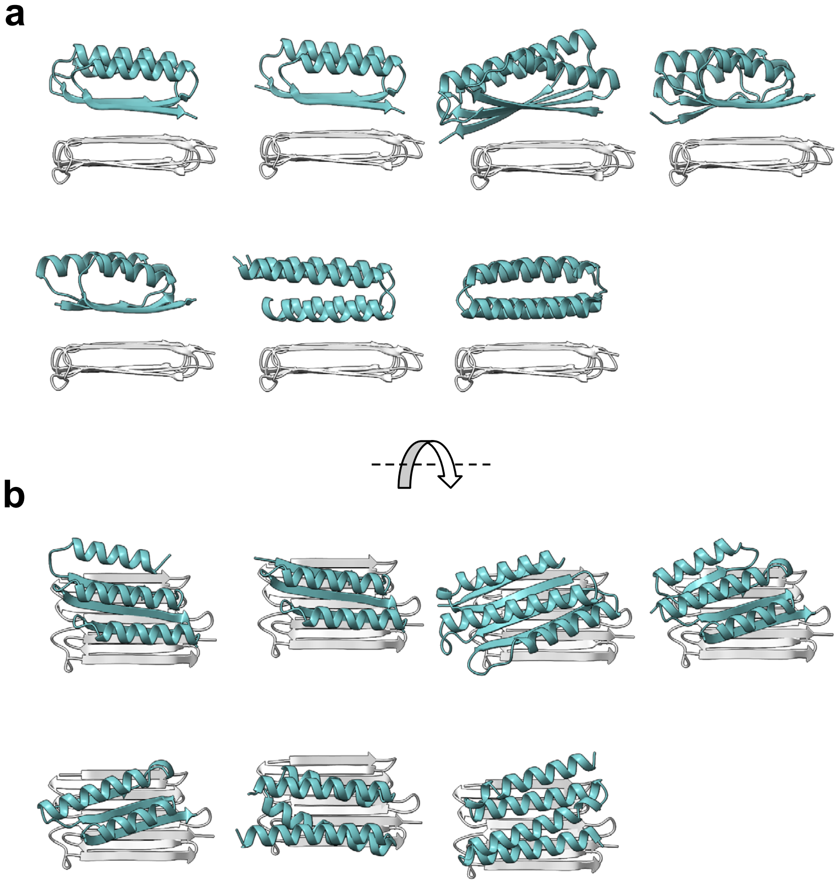


**Figure S4**: **Partial diffusion starting points.** (a) Side and (b) top views of the seven structures that were used as starting points for partial diffusion. Each binder backbone is teal and RiAFP is white.

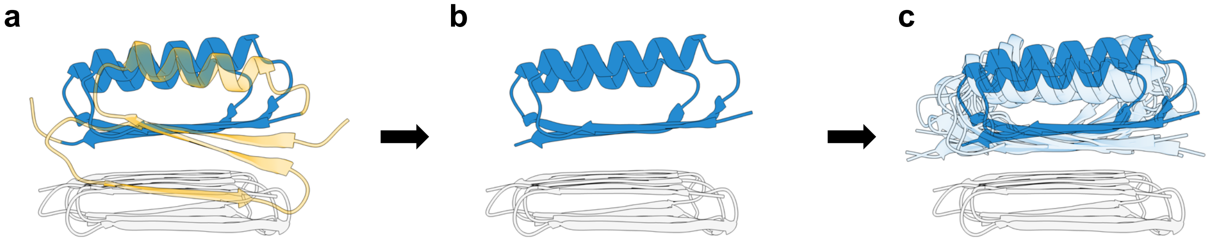


**Figure S5**: **Truncation and partial diffusion example.** An example of a case in which (a) the initial backbone was truncated, leaving (b) a binder structure with parallel beta-strands in the interface and alpha-helices on the opposing side, which was then (c) diversified with partial diffusion. RiAFP's location is on the bottom in white in all panels. In (a), the binder segments removed are transparent yellow and the portion kept is blue. In (c), the original truncated backbone is shown in opaque blue and the versions from partial diffusion are transparent blue.

#### 1.3 Analysis of designs in aggregate

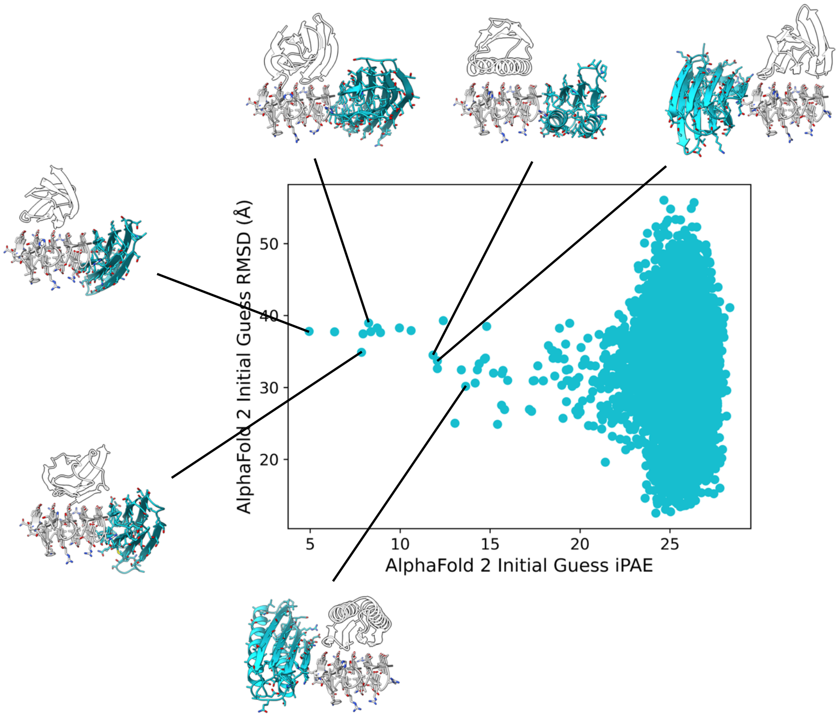


**Figure S6**: **Interaction prediction results.** AlphaFold 2[11] initial guess[12] results for all generated sequences (except for the later h8 no-target variants and the extended designs). For several examples with low iPAE values, the predicted structure is shown with RiAFP in white and the binder in cyan. A silhouette indicates the binder's designed location relative to RiAFP.

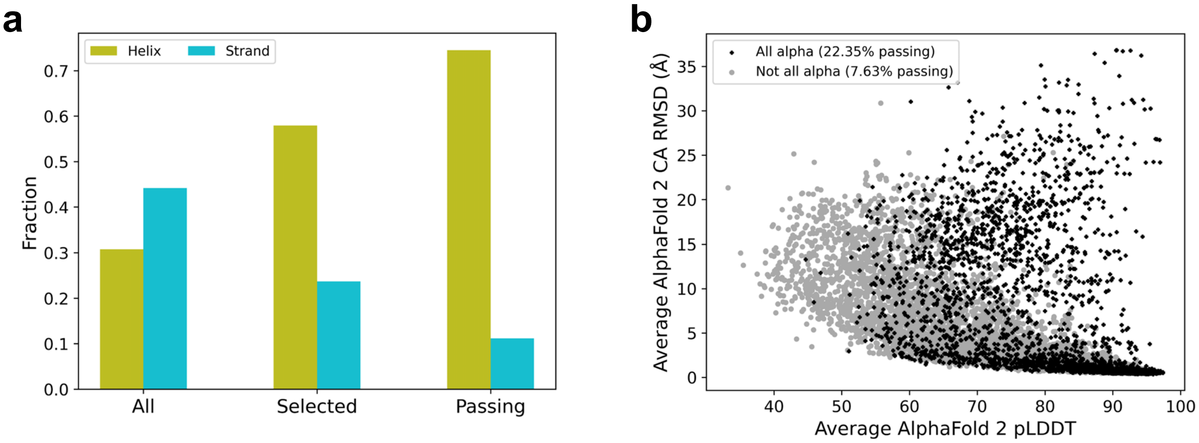


**Figure S7**: **Secondary structure analysis.** (a) Alpha-helix versus beta-strand content as determined by DSSP[10] for (from left to right) all backbones generated (except for extended h8 designs), all backbones used for sequence generation, and all backbones with at least one passing sequence (average pLDDT greater than 85 and alpha carbon RMSD less than 1.5 Å across all six AlphaFold/ESMFold[13] structures). (b) Average AlphaFold metrics for all designs (again excluding the later h8 variants), with those from all-alpha backbones in black and others in gray.

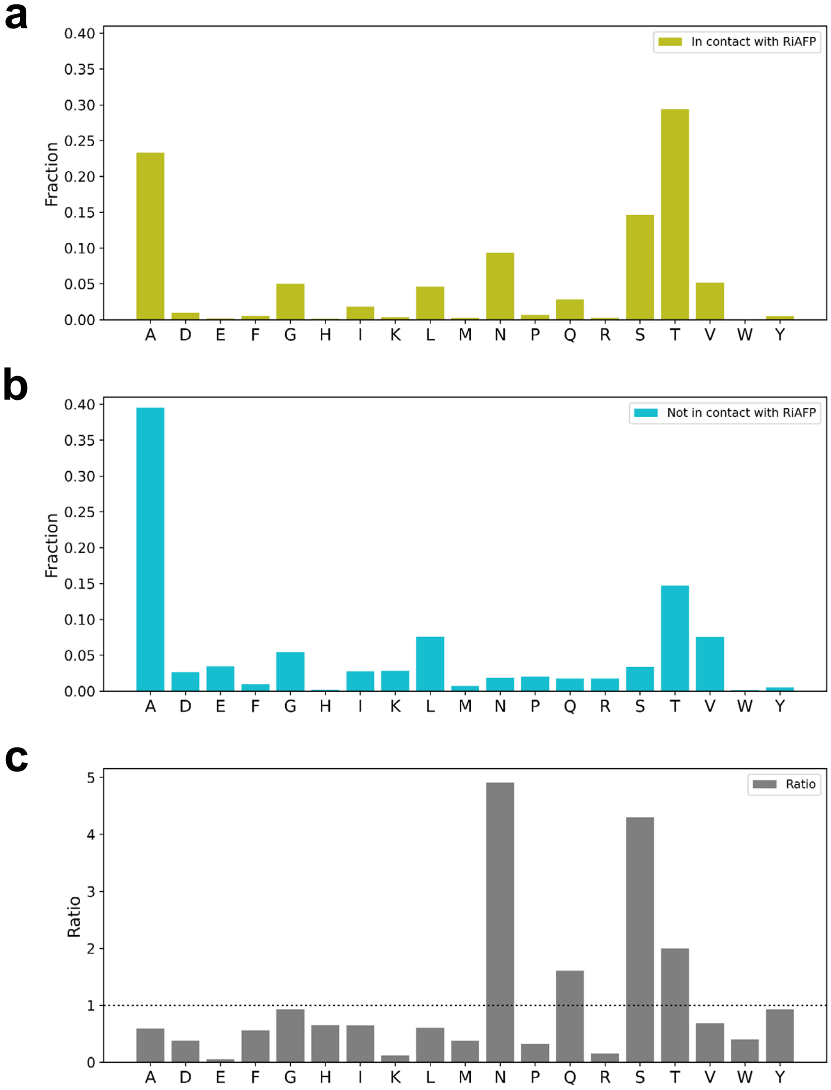


**Figure S8**: **Amino acid fractions.** Amino acid composition across all generated sequences (except for the later h8 variants) for (a) all residues with a backbone alpha carbon within 8 Å of an alpha carbon in RiAFP, and (b) all other residues. (c) The ratios of the former fractions to the latter.

### 2 Additional Experimental Details

**2.1 Expression selection details** After filtering designs based on AlphaFold 2[11,14] and ESMFold[13] predictions, 964 sequences passed our thresholds, a number much larger than we aimed to express and characterize. We subjectively selected 20 passing designs for expression (Supplementary Table **S2**, Supplementary Fig. **S9**a), prioritizing structural variety, diversity in interface features, and avoidance of hydrophobic patches in non-interfacial surfaces (which could cause aggregation). We used NetSolP[15] to predict solubility and usability scores for all passing sequences; we did not filter or rank designs based on these scores but the usability scores, which varied more widely than the solubility scores, were a minor additional factor in our selection of sequences for expression.

We included eight alpha-helix bundles, as helix bundle backbones were highly designable (i.e., likely to produce passing sequences) (Supplementary Fig. **S7**). Six of them were four-helix bundles as this type was common due to the binder length range we had sampled; one other (h3) contained five helices with three contacting RiAFP, and another (h4) consisted of six helices with two on RiAFP’s surface. All had antiparallel interfacial helices except for h8, which had two interfacial helices pointing in the same direction. Our chosen helix bundles encompassed designs from different RFdiffusion models and ProteinMPNN[8] sampling temperatures as well as two (h7 and h8) from partial diffusion. Only one (h5) had the pattern TXXXAXXXAXXT (two threonines with the spacing seen in type I AFP sequences and alanines at the conserved positions[16–21]) in one of its interfacial helices. h2 and h8 had average NetSolP usability scores above 0.7 which was uncommon among our passing sequences.

Next, we identified two structures to include with antiparallel beta-sheet interfaces: one (a1) with a somewhat twisted surface containing five interfacial strands pointing in alternating directions, and one with a flatter interfacial surface made up of four strands, three of which point in one direction while an intervening strand is antiparallel to the others. The latter backbone had unstructured terminal tails where ProteinMPNN installed alanines and yielded sequences that sometimes contained hydrophobic residues on the face opposite RiAFP. We therefore included three versions (a2-4) in the expressibility evaluation in case these traits caused expression problems: one from the original backbone and a sampling temperature of 0.000001, one from the original backbone with a temperature of 0.1, and one from a backbone with the terminal tails truncated out and a temperature of 0.000001, respectively. All four designs in the antiparallel group had interfaces that were rich in threonine but also contained other amino acids. The design e1, in a category of its own, was included because of its significant contrast with the rest of the selected designs. Its core beta-sheet presented an interfacial strand perpendicular to RiAFP's IBS, with alpha-helices on either side of the beta-sheet, one of which lay flat on RiAFP.

Lastly, we included seven designs with parallel beta-sheet interfaces. This type was explored because we were intrigued by the balance of similarity and difference to known IBP structures. Natural IBPs with beta-solenoid structures also have parallel beta-strands making up their ice-binding surfaces, which are typically very flat and often contain TXT motifs[1,22–28]. Our designs on the other hand had less regularity and varying degrees of twist in the interfacial sheet, and they had alpha-helices on their opposing sides. Interfacial parallel beta-sheets were relatively infrequent among our generated backbones and sometimes occurred in backbones with problematic overhang, as displayed in Supplementary Fig. **S5**. Truncation and partial diffusion allowed us to use and diversify these cases. Among the seven included in the expressibility evaluation, six (p1-6) had three interfacial strands and one had four (p7). p1's surface was highly curved, p2's was especially flat, and the others were intermediate in flatness. The interfacial residues of p1 and p3-6 were predominantly threonine, while p2 and p7 had a larger proportion of other amino acids in their surfaces designed on RiAFP. Designs p3, p4, and p5 originated from one readily designable backbone that had yielded many passing sequences.

Based on the expressibility evaluation results, 14 of the 20 designs had soluble expression levels of at least 20 mg/L (Supplementary Fig. **S9**b, Supplementary Table **S2**). Among those 14 designs, GenScript flagged three (h3, h4, and h6) as having weak western blot signals, potentially suggesting inaccessibility of the hexahistidine tag which could complicate the downstream Ni column purification. We scaled up and purified all of the 11 other designs meeting the 20 mg/L soluble expression level threshold, and only the best-expressing design (h6) out of those with the weak western blot signals.

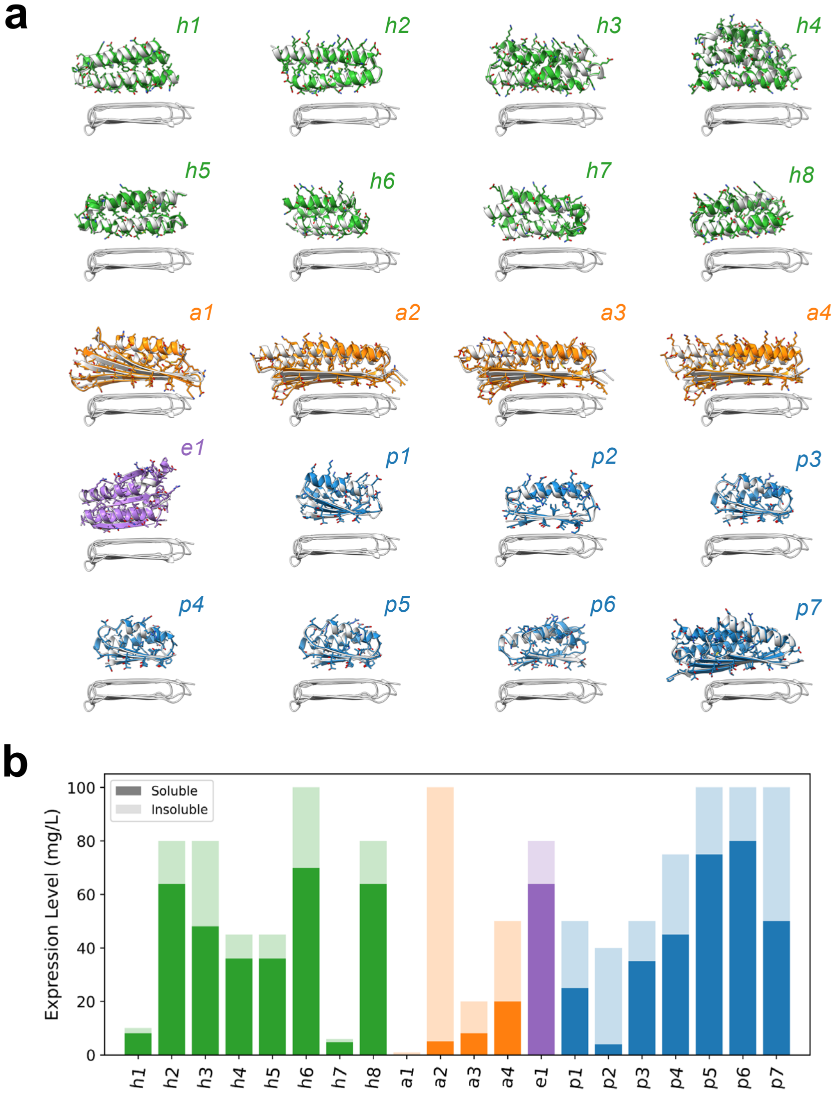



**Figure S9**: **Expressibility evaluation for 20 designs.** (a) AlphaFold rank 1 structures of the 20 designs included in the small-scale expressibility evaluation, each aligned to its designed location. The binder backbones and RiAFP are white; the predicted structures are green, orange, purple, and blue (colored by structure category). (b) Expression levels from the small-scale evaluation. The soluble fraction is shaded darker in each bar.

**Table S2**: The 20 designs selected for the small-scale expressibility evaluation, and the results of the evaluation.

| Label | Type | RFdiffusion Batch | Partial Diffusion | ProteinMPNN Temperature | NetSolP Solubility[1] | NetSolP Usability[1] | Expression Level | % Soluble |
|---|---|---|---|---|---|---|---|---|
| h1 | helix bundle | 3 | No | 0.1 | 0.862 | 0.549 | 10 mg/L | 80 |
| h2 | helix bundle | 6 | No | 0.000001 | 0.940 | 0.711 | 80 mg/L | 80 |
| h3 | helix bundle | 6 | No | 0.000001 | 0.906 | 0.512 | 80 mg/L | 60 |
| h4 | helix bundle | 6 | No | 0.1 | 0.852 | 0.393 | 45 mg/L | 80 |
| h5 | helix bundle | 6 | No | 0.000001 | 0.918 | 0.643 | 45 mg/L | 80 |
| h6 | helix bundle | 6 | No | 0.000001 | 0.900 | 0.557 | 100 mg/L | 70 |
| h7 | helix bundle | 13 | Yes | 0.000001 | 0.910 | 0.605 | 6 mg/L | 80 |
| h8 | helix bundle | 14 | Yes | 0.000001 | 0.953 | 0.754 | 80 mg/L | 80 |
| a1 | antiparallel sheet | 2 | No | 0.000001 | 0.893 | 0.601 | 1 mg/L | $<1$ |
| a2 | antiparallel sheet | 7 | No | 0.000001 | 0.903 | 0.584 | 100 mg/L | 5 |
| a3 | antiparallel sheet | 7 | No | 0.1 | 0.814 | 0.454 | 20 mg/L | 40 |
| a4 | antiparallel sheet | 7 | No | 0.000001 | 0.889 | 0.514 | 50 mg/L | 40 |
| e1 | strand edge | 7 | No | 0.000001 | 0.819 | 0.469 | 80 mg/L | 80 |
| p1 | parallel sheet | 7 | No | 0.000001 | 0.892 | 0.432 | 50 mg/L | 50 |
| p2 | parallel sheet | 8 | Yes | 0.000001 | 0.888 | 0.506 | 40 mg/L | 10 |
| p3 | parallel sheet | 12 | Yes | 0.000001 | 0.854 | 0.329 | 50 mg/L | 70 |
| p4 | parallel sheet | 12 | Yes | 0.000001 | 0.908 | 0.512 | 75 mg/L | 60 |
| p5 | parallel sheet | 12 | Yes | 0.1 | 0.896 | 0.503 | 100 mg/L | 75 |
| p6 | parallel sheet | 12 | Yes | 0.000001 | 0.913 | 0.531 | 100 mg/L | 80 |
| p7 | parallel sheet | 10 | Yes | 0.000001 | 0.922 | 0.612 | 100 mg/L | 50 |

[1] Average predicted values for the designed sequence (without the expression tag).

#### 2.2 Expression details and outcomes

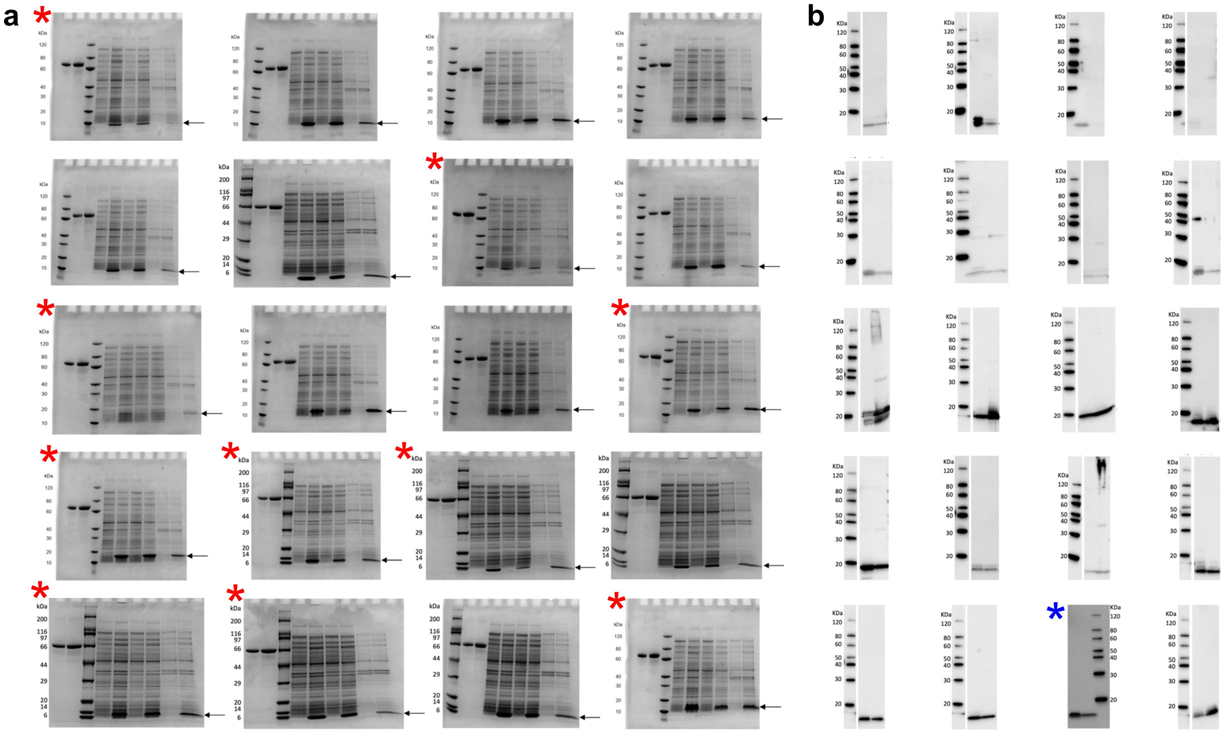


**Figure S10**: **SDS-PAGE and western blot images from the expressibility check.** SDS-PAGE gels from the expressibility evaluation (ordered from GenScript) for 20 designs, with the same layout as Supplementary Fig. S9a, e.g. h1-h4 in the top row, etc. Lanes are in the following order for images without red asterisks: protein marker, BSA (1 μg), BSA (2 μg), cell lysate without induction, cell lysate with induction for 16 h at 15 °C, supernatant of cell lysate without induction, supernatant of cell lysate with induction for 16 h at 15 °C, pellet of cell lysate without induction, and pellet of cell lysate with induction for 16 h at 15 °C. For images with red asterisks, the protein marker lane is after the two BSA lanes. (b) Western blot results from the expressibility evaluation, again with the same layout as Supplementary Fig. S9a. From left to right, the lanes are the western blot marker, the supernatant of the cell lysate with induction for 16 h at 15 °C, and the pellet of the cell lysate with induction for 16 h at 15 °C, except for the image marked with a blue asterisk which has the following order: supernatant of cell lysate with induction for 16 h at 15 °C, pellet of cell lysate with induction for 16 h at 15 °C, and western blot marker.

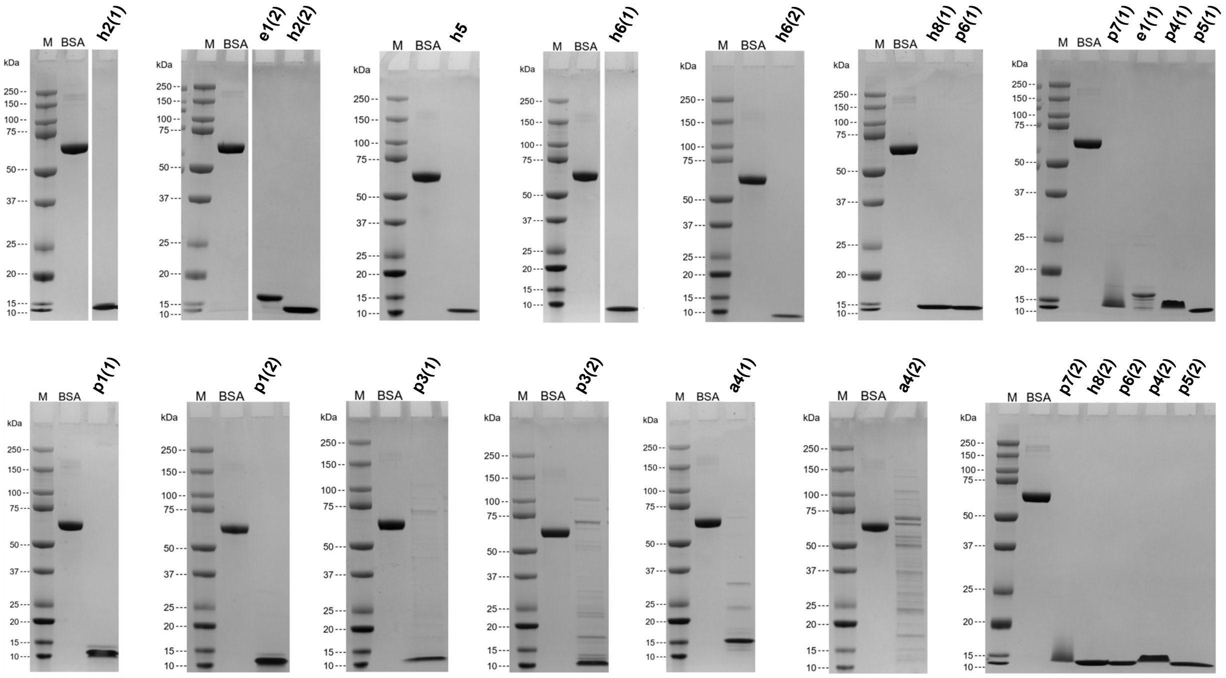


**Figure S11**: **Additional SDS-PAGE gels: full-scale expression.** SDS-PAGE gels provided by GenScript for purified samples of the 12 designs expressed at full scale. Lanes labeled M are the protein marker, and the BSA lanes are 2.0 μg. For the lanes containing the designed proteins, the label (e.g. h2) is followed by a number in parentheses if samples with distinct concentrations/purities were obtained, corresponding to the order of the values in Supplementary Table S3.

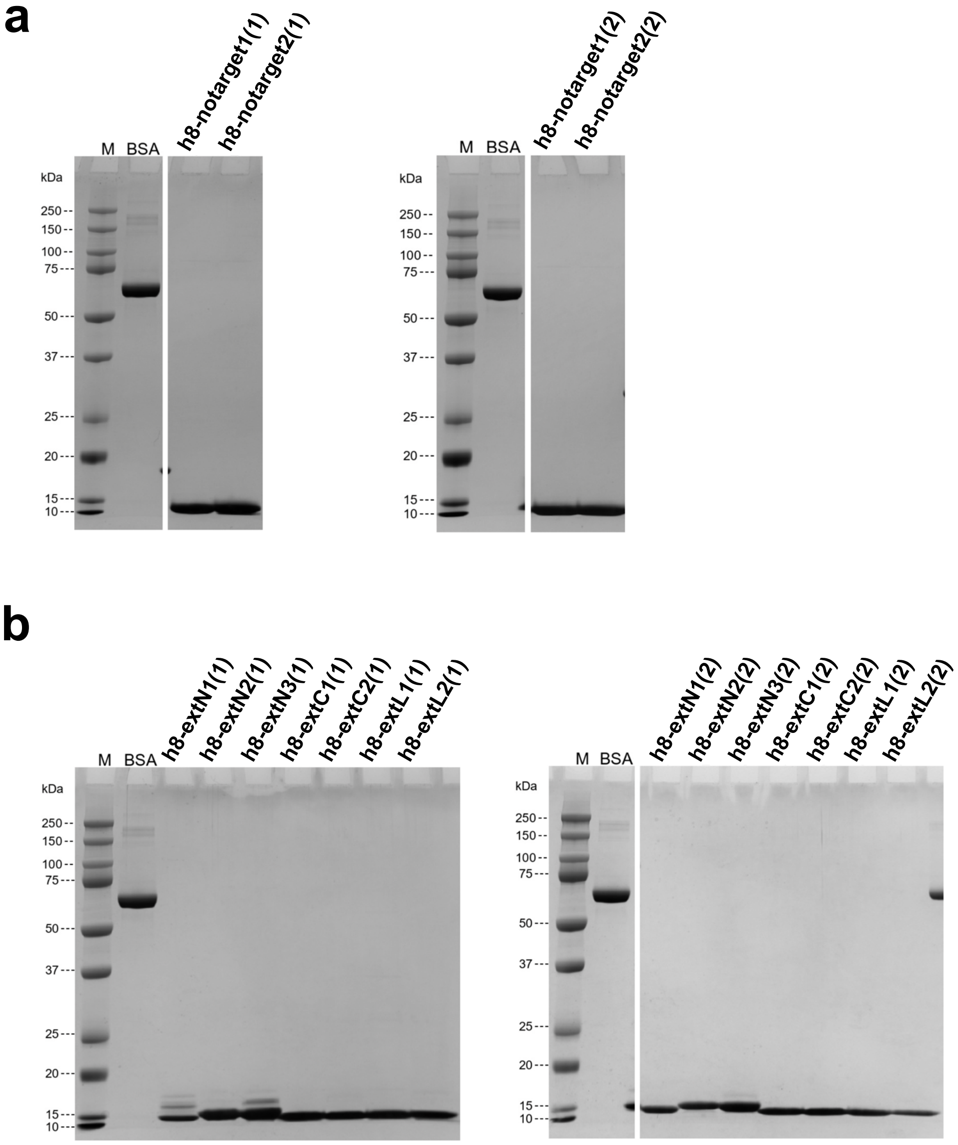


**Figure S12**: **Additional SDS-PAGE gels: h8 variants.** SDS-PAGE gels provided by GenScript for purified samples of (a) the no-target variants of h8 and (b) the extended h8 designs. Lanes labeled M are the protein marker, and the BSA lanes are 2.0 μg. Each label for the designs is followed by a number in parentheses because multiple samples with distinct concentrations/purities were obtained, corresponding to the order of the values in Supplementary Table S3.

**Table S3**: Expression and purification outcomes reported by GenScript.

| Label | Expression Volume | Total Mass Obtained | Concentration[1] | Purity[1] |
| --- | --- | --- | --- | --- |
| h2 | 0.5 L | 14.72 mg | 0.62, 0.30 mg/mL | ≥95, ≥95% |
| h5 | 1 L | 30.52 mg | 1.09 mg/mL | ≥95% |
| h6 | 1 L | 26.32 mg | 0.16, 0.91 mg/mL | ≥95, ≥95% |
| h8 | 0.5 L | 8.16 mg | 0.27, 0.24 mg/mL | ≥95, ≥95% |
| a4 | 1 L | 10.86 mg | 0.12, 0.50 mg/L | ≥75, <30% |
| e1 | 0.5 L | 24.8 mg | 1.05, 0.50 mg/mL | ≥60, ≥90% |
| p1 | 1 L | 10.92 mg | 0.15, 0.28 mg/mL | ≥95, ≥90% |
| p3 | 1 L | 3.76 mg | 0.02, 0.16 mg/mL | ≥85, ≥50% |
| p4 | 0.5 L | 11.68 + <1.92 mg | 0.73, <0.12 mg/mL | ≥95, ≥95% |
| p5 | 0.5 L | 16.96 + <1.92 mg | 1.06, <0.12 mg/mL | ≥95, ≥95% |
| p6 | 0.5 L | 10.72 mg | 0.37, 0.30 mg/mL | ≥95, ≥95% |
| p7 | 0.5 L | 25.6 mg | 1.03, 0.57 mg/mL | ≥90, ≥95% |
| h8-notarget1 | 0.5 L | 5.92 mg | 0.20, 0.17 mg/mL | ≥95, ≥95% |
| h8-notarget2 | 0.5 L | 5.92 mg | 0.21, 0.16 mg/mL | ≥95, ≥95% |
| h8-extN1 | 0.5 L | 8.88 mg | 0.24, 0.21 mg/mL | ≥80, ≥95% |
| h8-extN2 | 0.5 L | 5.12 mg | 0.14, 0.12 mg/mL | ≥95, ≥95% |
| h8-extN3 | 0.5 L | 6.00 mg | 0.18, 0.13 mg/mL | ≥85, ≥95% |
| h8-extC1 | 0.5 L | 3.68 mg | 0.11, 0.08 mg/mL | ≥95, ≥95% |
| h8-extC2 | 0.5 L | 4.16 mg | 0.11, 0.10 mg/mL | ≥95, ≥95% |
| h8-extL1 | 0.5 L | 4.64 mg | 0.11, 0.12 mg/mL | ≥95, ≥95% |
| h8-extL2 | 0.5 L | 4.80 mg | 0.15, 0.10 mg/mL | ≥95, ≥95% |
| h8[2] | 1 L | 12.20 mg | 1.69, 1.70 mg/mL | ≥95, ≥95% |
| h8-extN3[2] | 0.5 L | 27.52 mg | 1.19, 1.06 mg/mL | ≥95, ≥95% |
| h8-extN3-GB1[2] | 0.5 L | 19.12 mg | 2.98, 2.64 mg/mL | ≥90, ≥95% |

[1] Multiple values are shown in cases where the final samples came from different batches or different imidazole fractions (300 mM or 50 mM) as part of a single expression order.

[2] Additional samples ordered and concentrated for further experiments (gels not included in Supplementary Fig. **S11**,**S12**).

**Table S4**: Concentrations (in μM) used for experiments. Figure numbers are in parenthesis.

| Label | Molecular Weight | Circular Dichroism | Cryoscopy |
| --- | --- | --- | --- |
| h2 | 11.305 kDa | 54.8 (2a) | 54.8 (2a) |
| h5 | 10.758 kDa | 127 (2a) | 101.3 (2a), 127 (**S14**a), 76[1] (**S14**a) |
| h6 | 9.277 kDa | 123 (2a) | 98.1 (2a), 123 (**S14**b), 74[1] (**S14**b) |
| h8 | 10.852 kDa | 24.9 (2a, **S13**c, **S15**a) | 24.9 (2a, 3b, **S16**, **S17**),<br>18 (**S17**), 155.7 (**S17**),<br>19[1] (3c, **S17**), 117.1[1] (3d, **S17**) |
| a4 | 14.104 kDa | 35.5 (2b) | 35.5 (2b) |
| e1 | 15.373 kDa | 68.3 (2c) | 68.3 (2c) |
| p1 | 8.447 kDa | 33.1 (2d) | 33.1 (2d) |
| p3 | 7.512 kDa | 21.3 (2d) | 21.3 (2d) |
| p4 | 7.651 kDa | 95.4 (2d) | 95.4 (2d) |
| p5 | 7.560 kDa | 140.2 (2d) | 140.2 (2d) |
| p6 | 7.977 kDa | 46.4 (2d) | 46.4 (2d) |
| p7 | 13.307 kDa | 77.4 (2d) | 77.4 (2d) |
| h8-notarget1 | 11.319 kDa | 17.7 (**S13**) | 17.7 (**S13**), ∼14[1] (**S13**) |
| h8-notarget2 | 11.262 kDa | 18.6 (**S13**) | 18.6 (**S13**), ∼14[1] (**S13**) |
| h8-extN1 | 14.387 kDa | 16.68 (**S18**a) | 12.54[1] (**S18**a) |
| h8-extN2 | 14.985 kDa | 9.34 (4b) | 7.02[1] (4b), 16 (**S18**d) |
| h8-extN3 | 14.953 kDa | 12.04 (4b) | 9.05[1] (4b, **S19**a), 15.7[1] (4c),<br>61.03[1] (**S19**b), 12.04, 21 (**S18**e) |
| h8-extN3-GB1 | 21.573 kDa | N/A | 103.8[1] (**S20**), 138.1 |
| h8-extC1 | 15.068 kDa | 7.30 (**S18**b) | 5.48[1] (**S18**b) |
| h8-extC2 | 15.489 kDa | 7.10 (**S18**b) | 5.34[1] (**S18**b) |
| h8-extL1 | 13.894 kDa | 7.92 (**S18**c) | 5.95[1] (**S18**c) |
| h8-extL2 | 14.431 kDa | 10.39 (**S18**c) | 7.81[1] (**S18**c) |

[1] With 0.5 M sodium citrate.

**Table S5**: Sequences expressed (Part 1).

| Label | Sequence Expressed |
| --- | --- |
| h1 | MGSSHHHHHHSSGVQAAIDQVAANFAAAAAAASPATQPTVAAIATAATTN<br>LTNNAAAGNLAAAATNTTSYATTVVNTAASDSPEAQAKVKELADAAIEAAKAAAA |
| h2 | MGSSHHHHHHSSGMEEKLKKEILEALEKAKKKFEELGDATGAANMTNMQT<br>VVKNSDLDTAFTNLINAATSLAANSKAAGNEETAKLAEELKKKIEKLKAEYKAA |
| h3 | MGSSHHHHHHSSGVKKALEELKKKLEEVKKLLEEAGFTAQAAAVDDVIKT<br>LDKDPAQGALQAGSAALSALGQVYAAASAEMKPEIAAAQAQVTDLQNQAS<br>TALQTKGLEETLKLTLKALEITKKVLEKFLKA |
| h4 | MGSSHHHHHHSSGSKLTAANATATSITNLAAAARTLLAAGNVTAALNTLA<br>TALTTAATAAEAGVPPEGLAKLADAVTEVAEIIIELAPLAPEEAAELARA<br>AARVARALAERDPRLAPKAREIALRLAEAVPGEAGEEARRIAEELA |
| h5 | MGSSHHHHHHSSGDATVQKINELLDNAIAKLTAAATATAAQRATLVNQAT<br>TDLTAAMAAIAAAGAAGTAAQAKLAAATTTINAAAADASKLPAAVATLKAVKAETLALLAA |
| h6 | MGSSHHHHHHSSGSANLETAKRYAEEAAKLSGLEEVKKALEEALKLAEAG<br>DSAAAQTLILTTANTAATKLDTATATQVTTLANNAANAIAG |
| h7 | MGSSHHHHHHSSGEVKAAADAAEKKLDAAIAKANADGNTGLATSLTTLKT<br>TFKTAVAAGDASTANGIANTLANLAAQPAFAAIAPELKAAAEAAKKAAEAIKAA |
| h8 | MGSSHHHHHHSSGTATTVTNQINNLITEGNGLIAQGKFEEGAEKVKKAAE<br>LAIKNAATLTAAQLTSIINALAATADQATQLNEETGKKIKEEQKKVEAAAKAVA |
| a1 | MGSSHHHHHHSSGATVTFTLSFTATGRMTPAEAQALAARLEAAFRAALPA<br>PAAVSSTTSTTTHNGVTSLTVTLTSTVDATPAQAAAAVADFVARALALAR<br>AEPGITQATVTASALNTDTGQSTGASATYQRPP |
| a2 | MGSSHHHHHHSSGAAASTTQTQTITVTATGNAAEAVAKAKAAAEQFKAAV<br>DAANAALTAAAAAGASNATATLSLTLTGTTAEAAEILKKAYEEAKAKADA<br>TAATIATTYGYSTTTSAGFSVSSDGSTATVGLTLTASRAA |
| a3 | MGSSHHHHHHSSGAAASVTQTQTITRTATGTPEEADALAREAAEEFLAAT<br>DAFNAAMIAAAAAGASGATATLTLTLTGTTPRAAELLRETAERAAAAAAA<br>TAAYIATTYGYSTTTSSGFSVSPDGSEATVGLTLTALRAP |
| a4 | MGSSHHHHHHSSGANVTQTQTITVDATGTEEEAVKKAKEMAEKAKKATDE<br>FNKLAIEAAKAGATGVTGTLSATLNGVTPEAAEIMKKTADEMNAKATATA<br>AYIATTYGYSTTTSSGFSVSSDGSQANLGLTFTALKH |
| e1 | MGSSHHHHHHSSGLTTSTTATAAGVAFGVVLSSTTPEAAAAAALDTALAI<br>QATAGPRPLLITVVVSEGAPEVLAAARAGAEAVAERIARETGAPVEVEVV<br>AAPAEQVAAVAAEKIAALIARAVAAGADALLVVWSRTLSTADTTTINTAFNAAVAAAA |
| p1 | MGSSHHHHHHSSGTETITETITDEEDVEKAKEKVEKALKAGKAATVTLTS<br>AGGNTELLKKAEEAIKKVGAELGPATVTTTA |
| p2 | MGSSHHHHHHSSGSTGYTLTFSGVSDAAAAAQAAALVAAARADPNVASVT<br>LTSSGVNSAAIRETLRAAAAELRALPSVQAVTVTTN |
| p3 | MGSSHHHHHHSSGSVTSTTTPADTAAAARAKNTAARDTAEASGTALTITV<br>TGSAAQAAAARAVAATATGITVTLTTTT |
| p4 | MGSSHHHHHHSSGSVTSTTTPADTPEEAKAKNEAALATAQASGTSLTITV<br>TGTAAQAAAAREVAAKATGIAVTLTTTT |
| p5 | MGSSHHHHHHSSGAVTSTSTPGDTAEAVRAKHTAARDAAEASGTALTITV<br>TGSAAQADAAKAVAAKATGIAVTLTTTT |
| p6 | MGSSHHHHHHSSGATTITATVTAANADEVADKIIAQATEAKNTKGETVTV<br>TVTGGAAATKVAERIKKNPAVDTVTATST |
| p7 | MGSSHHHHHHSSGAATTSVTFTVNNEDVPADALAAEFRAKIAAAAAAADT<br>VNVTISITLDLSGLSPEEAVARVTARAEAAADAARAAAAAATTATVNVSM<br>SVTADAATAAAAQAIADALAAEVAALGGSFTSSVTVAP |

**Table S6**: Sequences expressed (Part 2).

| Label | Sequence Expressed |
|---|---|
| h8-notarget1 | MGSSHHHHHHSSGTAETVTKQILELIKEGEKLIEQGKFEEGAEKVKKAAE<br>LAIKNAATLTAEQLKEIIKKLAEAAKKATQLNEETGKKIKEEQKKVEAAAKAVA |
| h8-notarget2 | MGSSHHHHHHSSGTAATVTEQIKKLIKEGKELIKQGKFEEGAEKVKKAAE<br>LAIKNAATLTAEQLKQIIKDLAEAAKEATQLNEETGKKIKEEQKKVEAAAKAVA |
| h8-extN1 | MGSSHHHHHHSSGAAAAAANAANTAANTAAGTGSLEEAKKAAEIVTALAA<br>AGATATAATTATNVINNMITAGNGAIAAGDFEKGAEHVKLAAELAIKLAA<br>TLTAAQLTSIINALAATADQATQLNEETGKKIKEEQKKVEAAAKAVA |
| h8-extN2 | MGSSHHHHHHSSGTTAAAVAAIEKAAEEGAKAASEVDAATATSVKTALNS<br>QAATAAANPALLPTAITNAINNLITAGNGAIAAGKFETGAKLVKAAAELA<br>ITNAATLTAAQLTSIINALAATADQATQLNEETGKKIKEEQKKVEAAAKAVA |
| h8-extN3 | MGSSHHHHHHSSGDAVVKKVTELAKAAAKEAAKNAALAGAAANITAQAAA<br>AVAAAATGTAAFATAVTNLINNMITAGNGAIAAGDFETGAKLVKYAAEIA<br>ITAAATLTAAQLTSIINALAATADQATQLNEETGKKIKEEQKKVEAAAKAVA |
| h8-extN3-GB1 | MGSSHHHHHHSSGTYKLILNGKTLKGETTTEAVDAATAEKVFKQYANDNG<br>VDGEWTYDDATKTFTVTEGGGSGGGSGDAVVKKVTELAKAAAKEAAKNAA<br>LAGAAANITAQAAAAVAAAATGTAAFATAVTNLINNMITAGNGAIAAGDF<br>ETGAKLVKYAAEIAITAAATLTAAQLTSIINALAATADQATQLNEETGKK<br>IKEEQKKVEAAAKAVA |
| h8-extC1 | MGSSHHHHHHSSGTATTVTNQINNLITEGNGLIAQGKFEEGAEKVKKAAE<br>LAIKNAATLTTAQLISIINALAATAIQAAQLNEETGKKIAEELQKVAEAG<br>LAVTKARSAADLTTFATNVTNTATALANSVPSLKPYADATIKAAADA |
| h8-extC2 | MGSSHHHHHHSSGTATTVTNQINNLITEGNGLIAQGKFEEGAEKVKKAAE<br>LAIKNAATLTAAQLISIINALAATANQAYQLNKETGEKIAEELIKVIEAA<br>FAELKAKGASATTLNTLLNTANGAAASIENASGSKEIGDKIKKAAQDAYA |
| h8-extL1 | MGSSHHHHHHSSGTAATAALNADITTVTNQINNLITEGNGLIAQGKFEEG<br>AEKVKKAAELAIKAAKEAAKKIIELGSTTAANTLKAQLTSIINALAATAD<br>QATQLNEETGKKIKEEQKKVEAAAKAEFAKIAAA |
| h8-extL2 | MGSSHHHHHHSSGSAAATTLTANLTTVTNQINNLITEGNGLIAQGKFEEG<br>AEKVKKAAELAIKAADDAAKQIATLSTADATTVSTTLSAQLTSIINALAA<br>TADQATQLNEETGKKIKEEQKKVEAAAKANLAKINAYIAA |

**2.3 The h8 “no-target” variants** To design the no-target variants, h8’s sequence was threaded onto its RFdiffusion backbone and, accounting only for the binder structure, ProteinMPNN was used to update the 17 residues that had originally had alpha carbons within 8 Å of any alpha carbon in RiAFP (Supplementary Fig. **S13**a). All other residues were kept fixed. We generated 32 sequences at each of two sampling temperatures (0.000001 and 0.1). Two sequences (one from each sampling temperature) with average pLDDT greater than 92 and alpha carbon RMSD less than 0.8 Å across all AlphaFold 2 and ESMFold structures were expressed and purified. These two sequences each differed from h8 at all 17 redesigned positions, with charged residues frequently added, and differed from each other at ten positions. Supplementary Fig. **S13**c displays their redesigned surfaces, CD spectra, and ice crystal morphologies. Both of the variants had alpha-helical content comparable to that of h8 (Supplementary Fig. **S13**b,c).

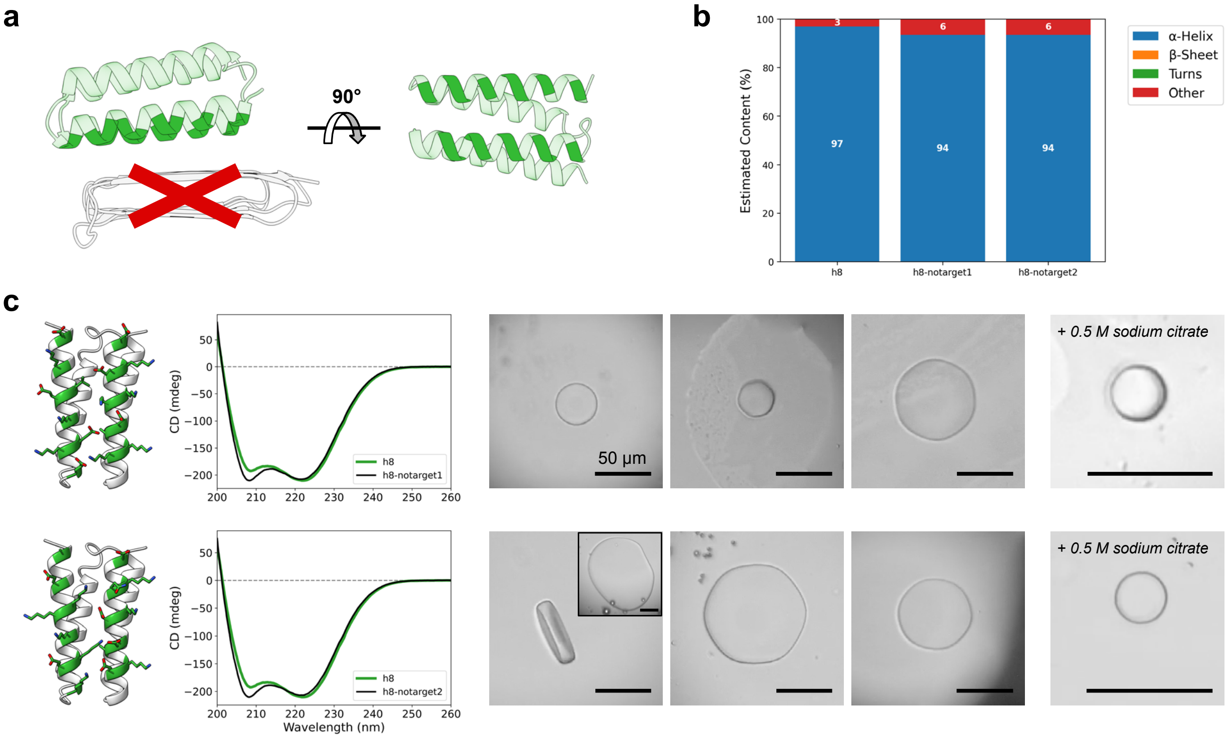


**Figure S13**: **The h8 no-target variants.** (a) Illustration of our approach for creating the “no-target” variants of h8, with its RiAFP-contacting positions (shaded darker green) redesigned without considering RiAFP. (b) Secondary structure content for h8 and the two no-target variants, estimated from the CD spectra in PBS using the BestSel webserver[29,30] with a wavelength range of 200-250 nm. (c) AlphaFold rank 1 structures, CD spectra, and ice crystal photographs without (three images) and with (one image) 0.5 M sodium citrate for the two no-target variants expressed. In the structures, redesigned residues are colored green, with their side chains shown. The variants’ CD spectra were normalized to match the distance between zero and the minimum in h8’s spectrum. h8-notarget1 and h8-notarget2 had concentrations of 17.7 µM and 18.6 µM in PBS, respectively, with the added sodium citrate diluting the samples to $\sim$14 µM. The elongated shape in the first ice crystal photograph for h8-notarget2 rotated over the course of the observation to show a disc with a slightly flattened edge (inset). All scale bars are approximately 50 µm.

#### 2.4 Additional CD and cryoscopy data

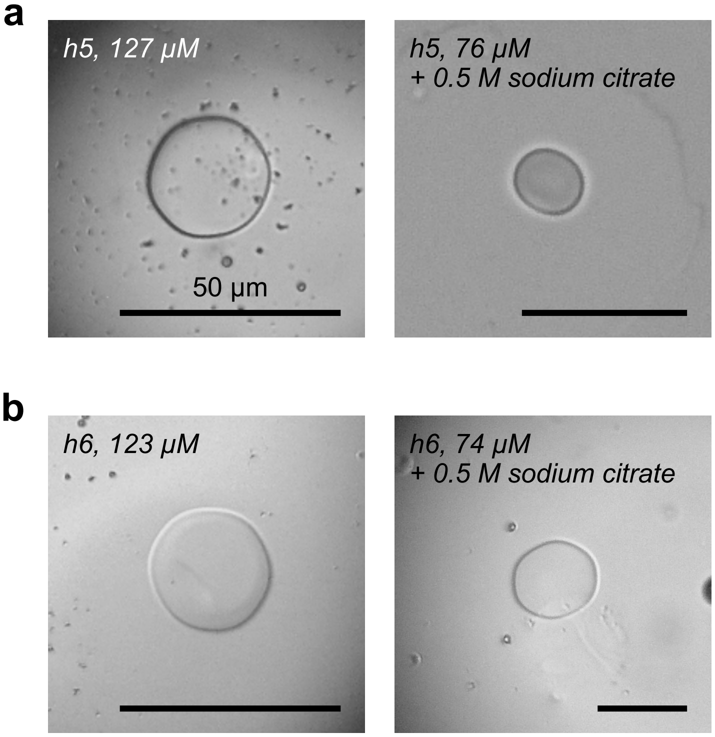



**Figure S14**: **Further characterization of h5 and h6.** Additional ice shaping data for (a) h5 in just PBS at ∼127 μM (left) and ∼76 μM with 0.5 M sodium citrate (right), and (b) h6 in just PBS at ∼123 μM (left) and ∼74 μM with 0.5 M sodium citrate (right).

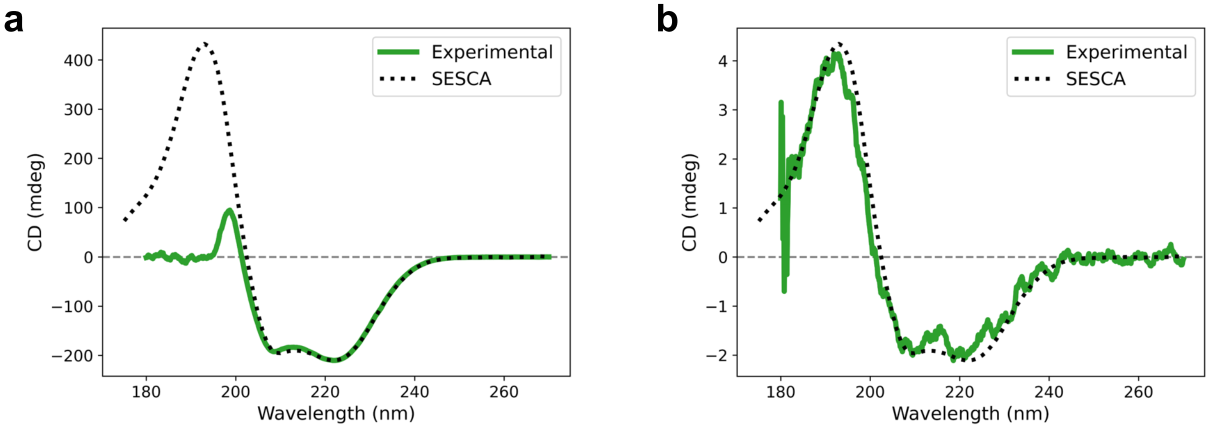


**Figure S15**: **Additional CD data for h8.** Uncropped comparisons of experimental and normalized predicted[31] CD spectra for (a) h8 in PBS and (b) h8 dialyzed into water.

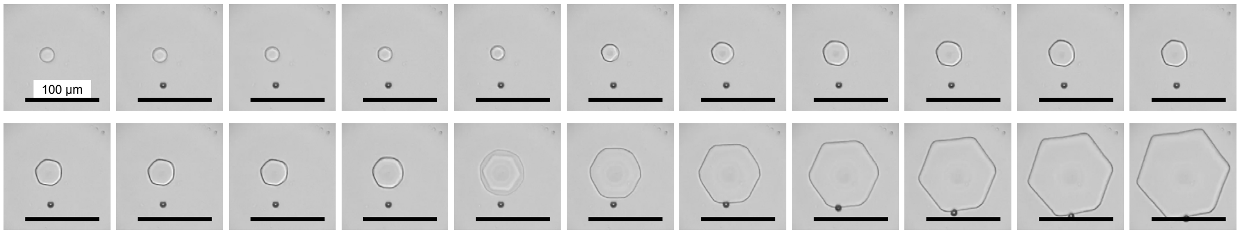


**Figure S16**: **Time-lapse images of an ice crystal growing with h8.** Snapshots of ice crystal growth in the presence of h8 (24.8 µM) in PBS, at 2-second intervals. Scale bars are approximately 100 µm.

| Concentration | Citrate | Shapes Observed | Representative Images |
| --- | --- | --- | --- |
| 24.9 μM | No | Bipyramid: 2x<br>Hexagon: 6x<br>Flattened edges: 2x<br>Circular disc: 2x | 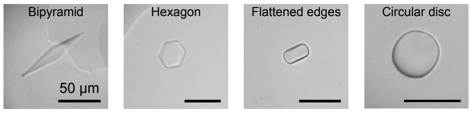 |
| 18 μM | No | Weakly defined hexagon: 1x<br>Flattened edges: 2x<br>Circular disc: 1x | 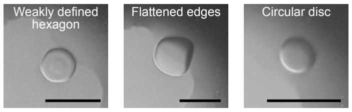 |
| 155.7 μM | No | Circular disc: 4x | 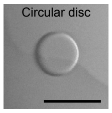 |
| 19 μM | Yes | Bipyramid: 3x<br>Hexagon: 1x<br>Weakly defined hexagon: 1x<br>Flattened edges: 2x | 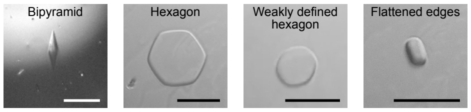 |
| 117.1 μM | Yes | Hexagon: 1x | 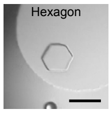 |

**Figure S17**: **h8 ice shaping summary.** Summary of all ice shaping outcomes observed for h8, including the number of independent measurements in which each shape occurred. Scale bars are approximately 50 μm.

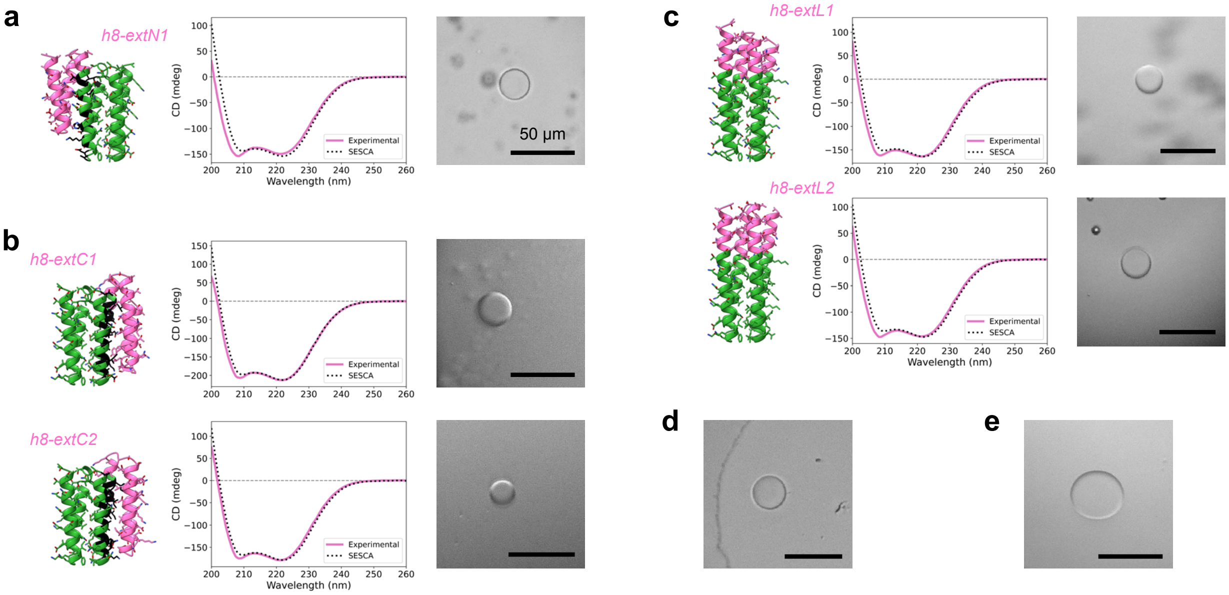



**Figure S18**: **Additional data for the extended h8 designs.** (a-c) AlphaFold rank 1 structures, CD spectra in PBS buffer at 20 °C plotted with normalized predicted spectra, and ice crystal photographs with 0.5 M sodium citrate for the extended h8 variants not shown in Fig. 4, including (a) the remaining N case design, (b) the C case designs, and (c) the L case designs. In the structures, the interfacial surface is facing out of the page, unaltered h8 residues are colored green, new regions are pink, and inpainted residues are black. (d) An ice crystal in the presence of h8-extN2 ($\sim$16 μM) in PBS. (e) An ice crystal in the presence of h8-extN3 ($\sim$21 μM) in PBS. Scale bars are approximately 50 μm.

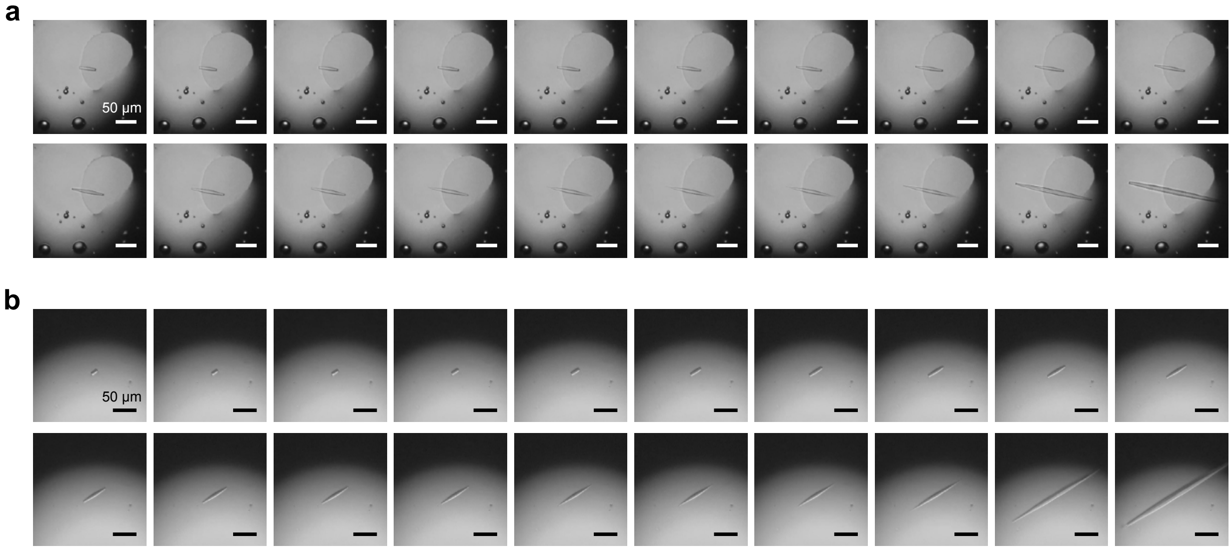



**Figure S19**: **Additional ice shaping data for h8-extN3.** Snapshots at 2-second intervals of ice crystal growth in the presence of h8-extN3 at (a) 9.05 μM and (b) 61.03 μM, both with 0.5 M sodium citrate. Scale bars are approximately 50 μm.

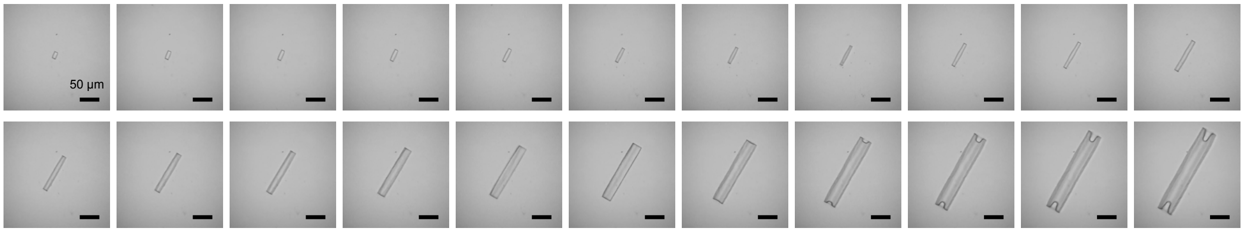


**Figure S20**: **Ice shaping data for h8-extN3 with an N-terminal solubility tag added.** Snapshots of ice crystal growth in the presence of h8-extN3-GB1 (103.8 μM) with 0.5 M sodium citrate, at 2-second intervals. Scale bars are approximately 50 μm.
